# Dissecting AIR9 function by rescuing the synthetic *tan1 air9* double mutant phenotype in *Arabidopsis thaliana*

**DOI:** 10.64898/2026.12.04.771220

**Authors:** Hong Liang, Lindy A. Allsman, Cassetty Habib, Alejandro Quinones, Emma Desany, Shreya Kalan, Katharina Bürstenbinder, Pradeep Dahiya, Miguel A. Andrade-Navarro, Bilal Ahmad, Alondra Contreras, Matthew Duong, Romandeep Kaur, Henrik Buschmann, Carolyn G. Rasmussen

**Author notes:** David Geffen School of Medicine at UCLA, Los Angeles, California, 90095. Department of Agronomy and Horticulture, University of Nebraska-Lincoln, Lincoln, NE, United States. School of Medicine, University of California, Irvine, California, 92697 (Matthew Duong).

## Abstract

Division plane positioning is important for growth and development in many organisms including plants. Two important microtubule-binding proteins, called AUXIN INDUCED IN ROOT CULTURES9 (AIR9) and TANGLED1 (TAN1) are together required for division plane positioning in *Arabidopsis thaliana* (Arabidopsis). The *tan1 air9* double mutants have division plane orientation defects, root twisting, and slower root growth while single mutants have only minor defects. Here, we identify the domains of AIR9 that are critical for promoting proper root growth, division plane orientation, and localization in the *tan1 air9* double mutant. The AIR9 protein contains a microtubule binding domain (MBD) at the N-terminus, a leucine-rich-repeat domain (LRR), and an A9 repeat domain with a coiled-coil domain (A9+CC) at the C-terminus. The Arabidopsis MBD binds to and co-localizes with microtubules. The MBD of *AIR9* homologs from streptophyte algae also confers microtubule localization. In contrast, AIR9 N-terminal domains or full-length AIR9 from several representative protozoa do not co-localize with plant microtubules. Neither the MBD nor any individual domains from the Arabidopsis AIR9 rescued the *tan1 air9* double mutant. However, AIR9 lacking the MBD, AIR9-(LRR+A9+CC), rescued the double mutant phenotypes. AIR9-(LRR+A9+CC) typically did not co-localize with the PPB or cortical microtubules, but instead localized to the division site from metaphase onwards. This study demonstrates that AIR9 binds microtubules via its N-terminus, but its essential function in division plane positioning and root growth are contained within protein-protein interaction domains at the C-terminus.

## Introduction

Precisely oriented cell division is crucial for plant development as plant cells are surrounded by polysaccharide-rich cell walls which define their shape and position within tissues (Cosgrove 2005; Gu and Rasmussen 2022). The orientation of the division plane is influenced by diverse cues including cell geometry, polarity signaling, developmental and mechanical stimuli (Minc and Piel 2012; Louveaux and Hamant 2013; Facette et al. 2019; Livanos and Müller 2019; Uyehara and Rasmussen 2023). During division plane establishment and maintenance, microtubules, F-actin, associated motor proteins and division-site localized proteins play important roles (Livanos and Müller 2019; Uyehara and Rasmussen 2023; Liu et al. 2025). During G2, before the onset of mitosis, a microtubule and microfilament structure is formed as a ring around the nucleus, called the preprophase band (PPB) (Gunning et al. 1978). The PPB subtends a region of the plasma membrane called the cortical division site(Van Damme et al. 2007; Smertenko et al. 2017). The location of the PPB accurately predicts the future orientation of the newly formed cell wall even though the PPB is disassembled before the spindle is completely formed. The preservation of the positional information for the future division plane is mediated by proteins that localize to the division site continuously throughout mitosis and the eventual cell division (Rasmussen and Bellinger 2018; Livanos and Müller 2019; Huang et al. 2024). Another microtubule and microfilament structure forms called the phragmoplast to build the new cell wall. The phragmoplast consists of two sets of antiparallel microtubules with their plus ends facing the cell center: it mediates cell plate formation and grows by centrifugal expansion toward the division site (Lee and Liu 2013; Murata et al. 2013; Smertenko et al. 2018). In turn, during the last stages, the phragmoplast is guided to the division site by cortical telophase microtubules that interact with division site localized proteins (Bellinger et al. 2023).

In both Arabidopsis and maize,TAN1 localizes to the division site after formation of the PPB until the end of cytokinesis (Walker et al. 2007; Martinez et al. 2017). In maize, the *tan1* mutant has a division plane orientation defect (Smith et al. 1996): the newly formed cell walls are often built in a location distinct from the division site specified by the PPB indicating a phragmoplast guidance defect (Martinez et al. 2017). TAN1 is a microtubule binding protein that mediates interactions between the phragmoplast, the division site, and additional microtubules that accumulate at the cell cortex in telophase (Smith et al. 2001; Martinez et al. 2020; Bellinger et al. 2023).

In Arabidopsis, *tan1* single mutants only show mild phenotypes (Walker et al. 2007; Mir et al. 2018). The *air9* mutants have no detectable division positioning phenotype, but when the *tan1* mutant is combined with the *air9* mutant, the double mutant generates small plants with division plane positioning defects, slow root growth, and aberrant root twisting (Mir et al. 2018). Functional analysis of TAN1 protein by transgenic rescue of the *tan1 air9* double mutant showed that the N-terminal region of TAN1 (TAN1_1-132_) is both necessary and sufficient to significantly rescue defects in root length, division positioning and root twisting (Mir et al. 2018; Mills et al. 2022). Further analysis revealed that the N-terminal domain of TAN1 maintained PHRAGMOPLAST ORIENTING KINESIN1 (POK1) at the division site after prophase. Disrupting TAN1 and POK1 interactions led to phragmoplast positioning defects and reduced the localization of both proteins at the division site after PPB disassembly (Mills et al. 2022).

The *AIR9* gene (AT2G34680) is a single copy gene in Arabidopsis, which was identified during a screen for mRNAs that were highly expressed in root cultures treated with auxin (Neuteboom et al. 1999). AIR9 has also been identified via a proteomic screen for microtubule-binding proteins (Korolev et al. 2005). The *air9* single mutant has no noticeable root length or division positioning defect in Arabidopsis (Buschmann et al. 2015; Mir et al. 2018). However, *AIR9* contributes to tracheary element patterning in Arabidopsis suspension cells: *AIR9* overexpression generated aberrantly pitted tracheary elements, while RNAi knockdown generated more spiral shaped tracheary elements after induction of tracheary element differentiation (Derbyshire et al. 2015).

The *AIR9* gene encodes a 187 kDa multi-domain protein which localizes to the cortical MT array in interphase, the PPB in late G2/prophase, and cell plate insertion site when phragmoplast reaches the cortex, and the cross walls after cytokinesis is complete (Buschmann et al. 2006, 2015). The N-terminal region contains a serine-rich microtubule-binding domain (MBD). The central region contains six leucine rich repeats (LRR) and the C-terminal region contains eleven tandemly repeated A9 domains followed by a coiled coil region at the C-terminus (A9+CC). The LRR, A9, and CC domains are thought to mediate protein-protein interactions. Indeed, the A9 domain interacts with a plant-specific kinesin-like calmodulin binding protein, KCBP (Reddy et al. 1996), that also localizes to the plant division site (Buschmann et al. 2015).

In this study, we show that *tan1 air9* double mutants generate aberrant PPB angles due both to alterations in cell shape and to PPB positioning defects, demonstrated via 3D modeling. AIR9 function was assessed through rescue of *tan1 air9* double mutants with a series of AIR9 constructs. Full-length AIR9 fused to yellow fluorescent protein rescued double mutant phenotype in root growth, root twisting and division plane orientation. Expression of the individual domains of AIR9 did not rescue the *tan1 air9* double mutant but localized to microtubules, the cytosol or the cell cortex. The MBD had a relatively high affinity for microtubules. To further explore the significance of microtubule binding in AIR9 proteins we investigated AIR9 homologs and the AIR9 N-terminal domain from algae and protozoa. Shorter N-terminal domains in representative streptophyte algae confer microtubule co-localization, while the protozoic AIR9 N-terminal domains do not co-localize with plant microtubules. Expression of Arabidopsis AIR9-(LRR+A9+CC) lacking this microtubule binding domain localized to the division site from metaphase onward and rescued the double mutant phenotype.

## Results

### The aberrant PPB angles in *tan1 air9* double mutant cells are due to PPB placement defects and to abnormal cell shapes

Previous live-cell imaging showed that the misoriented phragmoplasts observed in *tan1 air9* double mutant cells were due to the phragmoplast guidance defects: the expanding phragmoplast fails to track back to the division sites specified by the PPB, similar to maize *tan1* mutants (Martinez et al. 2017; Mir et al. 2018). Besides this later defect in division plane orientation, we observed apparent PPB positioning defects via widely variable PPB angles in *tan1 air9* double mutant cells (Mir et al. 2018; Mills and Rasmussen 2022; Mills et al. 2022). The variability in PPB angles either reflects a PPB placement defect or a cell shape alteration that indirectly influences PPB angle. Here, we used a mathematical model that uses a purely geometric approach (Brakke 1992) to predict the symmetric division plane in Arabidopsis root cells. Using the 3D shape of cells, we predicted the division plane, then compared it to the PPB location, as described (Martinez et al. 2018). The distance between the PPB location and the predicted division is referred to as PPB offset. Cells in which PPBs are in close proximity to an adjacent cell wall deviated from the geometric prediction: these were classified as cells with four-way junction avoidance, as previously described (Flanders et al. 1990; Martinez et al. 2018). There was no significant difference in PPB offset in cells with four-way junction avoidance between wild-type and *tan1 air9* double mutant PPBs (Supplementary Figure 1). In cells without four-way junction avoidance, we analyzed the correlation between PPB offset and cell abnormality index to determine whether there is a PPB placement defect or the observed aberrant PPB is due to cell shape alterations. While *tan1 air9* cells were more irregular than wild-type cells, there was no significant difference in the cell abnormality index, nor was there a significant relationship between PPB offset and abnormality. Therefore, we conclude that *tan1 air9* double mutants both have infrequent defects in PPB placement that are not explained by cell shapes as well as smaller PPB placement defects that are likely due to irregularly shaped cells (Figure 1).

**Figure 1.**
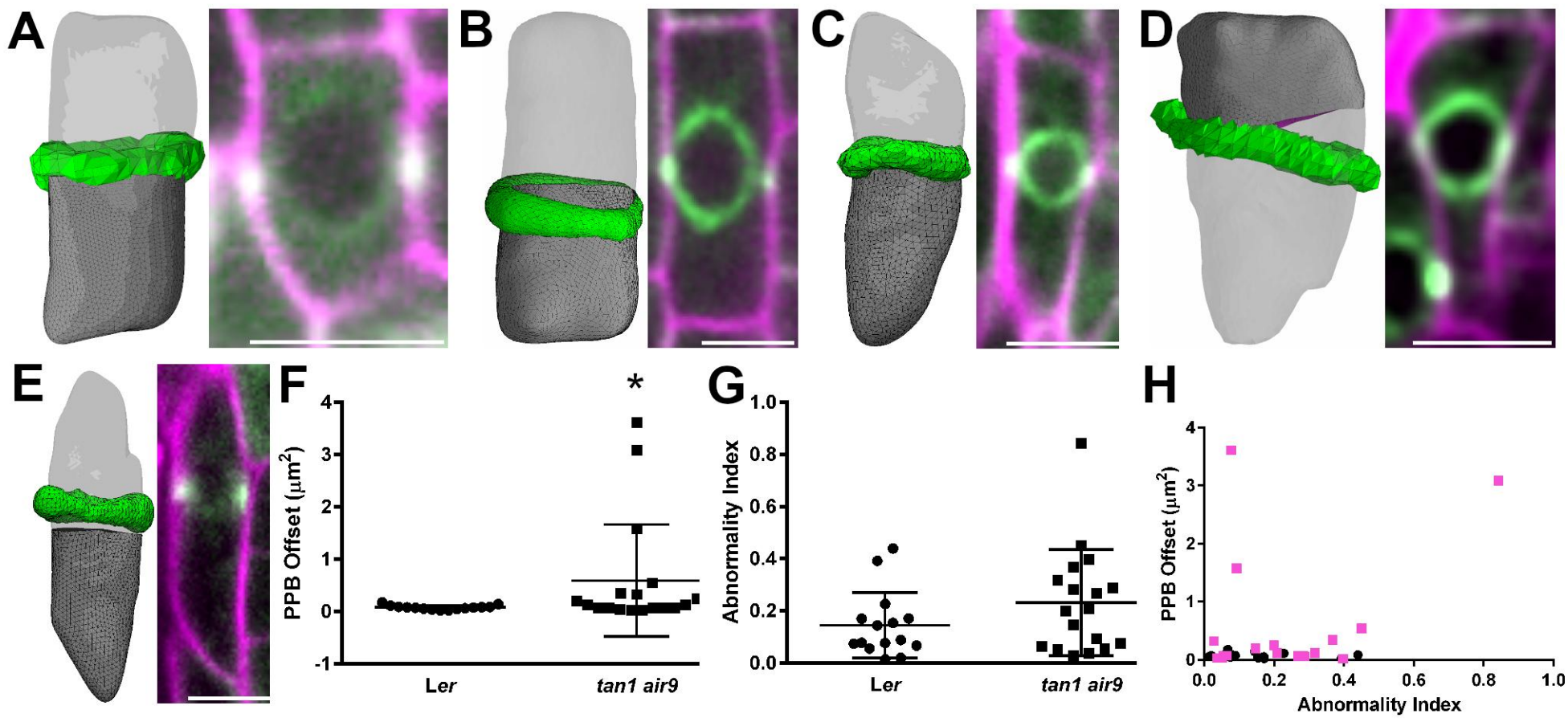
PPB offsets in *tan1 air9* double mutant cells are rare but related with altered cell shape. A-E) The predicted division overlaid with *in vivo* PPB location next to its micrograph of Arabidopsis root cells expressing CFP-TUBULIN to show PPB (green) and stained with the cell wall dye propidium iodide (magenta). A) Ler root cell with PPB offset of 0.038 **μ**m^2^ and abnormality index of 0.154. B) Ler root cell with PPB offset of 0.178 **μ**m^2^ and abnormality index of 0.067. C) *tan1 air9* double mutant root cell had a PPB offset of 0.073 **μ**m^2^ and abnormality index of 0.283. D) *tan1 air9* double mutant root cell with PPB offset of 3.087 **μ**m^2^ and abnormality index of 0.842. E) *tan1 air9* double mutant root cell with PPB offset of 3.61 **μ**m^2^ and abnormality index of 0.077. F) PPB offsets in L*er* and *tan1 air9* double mutant root cells have significantly different variances, asterisk (*tan1 air9*, n=18; *Ler*, n=15; F test, *P* <0.0001). G) Abnormality index showed no significant difference between L*er* and *tan1 air9* double mutant root cells. H) Abnormality index versus PPB offset (*Ler*, n=15; *tan1 air9*, n=18; Ler, rs = 0.03753, p (2-tailed) =0.4891; *tan1 air9*, rs = 0.09876, p (2-tailed) = 0.2041). Scale bar = 10**μ**m for all images.

To gain insight into how TAN and AIR9 function redundantly in division plane positioning and root growth, we tested whether the proteins interact by co-expressing *p35S:mScarlet-TAN1* and *p35S:YFP-AIR9* in *N. benthamiana* leaves. Both proteins co-localized with microtubules as previously described (Buschmann et al. 2006; Martinez et al. 2020) (Supplementary Figure 2A). As a control, we used known interacting partners by co-expressing *p35S:mScarlet-TAN1* and *p35S:YFP-POK1C,* which also co-localized with microtubules (Supplementary Figure 2B). Since co-localization of TAN and AIR9 on microtubules was observed, we performed co-immunoprecipitation (Co-IP) experiments to detect whether they interact. While interaction was detected by Co-IP between TAN1 and POK1, no interaction was detected between TAN1 and AIR9 (Supplementary Figure 2C, D). These data suggest that TAN1 and AIR9 do not interact, even indirectly, in the *N. benthamiana* system. Previously, no interaction was detected between TAN1 and AIR9 via the yeast-two-hybrid system (Mir et al. 2018). Together, these data suggest that TAN1 and AIR9 do not interact.

### Full length AIR9 rescues the *tan1 air9* double mutant phenotype

The gene structure of *AIR9* (AT2G34680), the mutant alleles used, and the schematics of the protein domains that are functionally characterized below are outlined in Figure 2. To determine whether re-introduction of AIR9 could rescue the short root phenotype, root twisting and division positioning defects of the *tan1 air9* double mutant phenotype, we generated a YFP-tagged AIR9 fusion driven by its own promoter (2,135 bp upstream of the start codon) and containing 325 bp of 3’ regulatory sequences (*pAIR9:YFP-AIR9*). This construct was transformed into *tan1 air9* double mutants, and several independently transformed events were analyzed in either the T2 or T3 generation. First, the meristematic zone of *pAIR9:YFP-AIR9 tan1 air9* lines was compared to *tan1* single mutants and *tan1 air9* double mutants. The *pAIR9:YFP-AIR9* transgene in *tan1 air9* mutants largely restored meristematic cell-file organization (Figure 3A). As a proxy measurement for division plane positioning defects, we measured the angle of the preprophase band and the phragmoplast compared to the mother cell wall. In *tan1* single mutants, this number hovers around 90 degrees (Figure 3B) as previously described (Mir et al. 2018). In contrast, *tan1 air9* double mutant division structure angles had high variance, indicating division positioning defects. *pAIR9:YFP-AIR9* reduced the division positioning defects of the *tan1 air9* mutant to *tan1* levels (Figure 3B). Root lengths, measured at 6 days after stratification, in roots expressing *pAIR9:YFP-AIR9* in *tan1 air9* double mutants grew significantly longer than *tan1 air9* double mutants alone (Figure 3C). Root twisting, a phenotype detected in the differentiation zone of roots where the first root hairs emerge, was measured by analyzing the angle between the transverse cell walls and the long axis of the root. Root twisting generated high angle variance in *tan1 air9* double mutants that was restored by introduction of *pAIR9:YFP-AIR9* (Figure 3D). Together, these data indicate that *pAIR9:YFP-AIR9* rescues the *tan1 air9* double mutant phenotypes.

**Figure 2.**
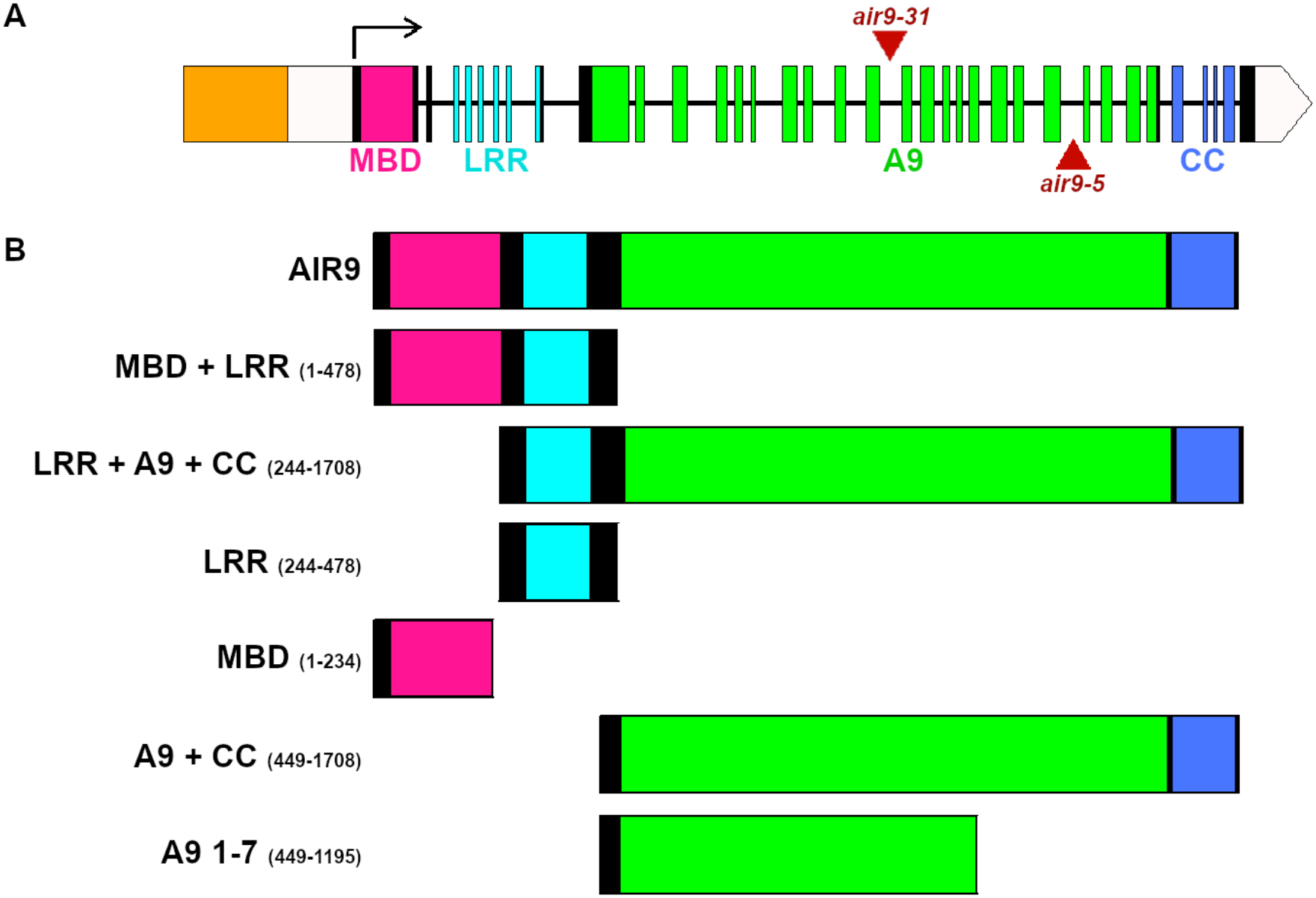
The genomic sequence of *AIR9* and schematics of the protein domains used in truncation analysis. A) Genomic sequence. Orange = *AIR9* promoter, white = 5’ and 3’ UTR respectively. Red arrowheads indicate the T-DNA insertion locations resulting in the *air9-5* mutation in the Col-0 ecotype and the Ds element insertion resulting in the *air9-31* mutation in the L*er* ecotype. Exons are labeled with corresponding protein domains: the microtubule binding domain MBD is pink, leucine rich repeats (LRR) are cyan, the immunoglobulin A9 repeats are green, and the C-terminal coiled-coil (CC) domain is blue. Black colored regions are amino acids between the defined domains. B) Schematics depicting the AIR9 protein and AIR9 protein fragments used in this study. Colors as in (A).

**Figure 3.**
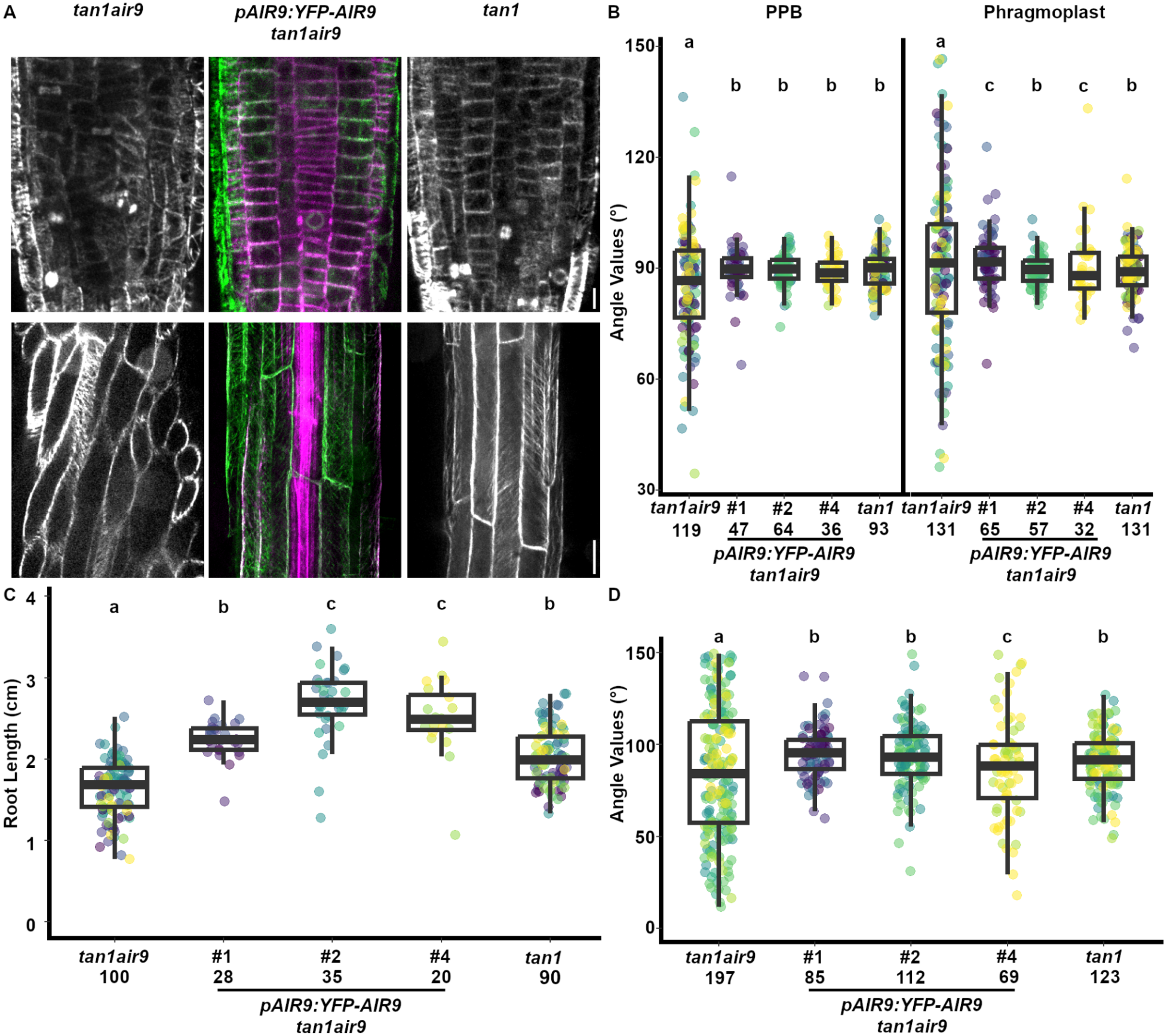
*pAIR9:YFP-AIR9* restores root growth, cell file rotation and division plane positioning in *tan1 air9* double mutants. A) Roots expressing the microtubule marker *mScarlet-MAP4* in *tan1 air9* double mutant (left), middle is *pAIR9:YFP-AIR9* in *tan1 air9* double mutant (YFP-AIR9 false-colored magenta, mScarlet-MAP4, green) and *tan1* single mutant with *mScarlet-MAP4* (right). Meristematic zone (top), scale bar = 10 μm, differentiation zone (bottom), scale = 30 μm. B) PPB and phragmoplast angle measurements compared by Levene’s test with Bonferroni correction. C) Root-length measurements from 6 days after stratification were compared by Welch’s pairwise t-test. D) Cell file rotation angles compared by Levene’s test with Bonferroni correction. Dots represent individual measurements, colors represent measurements from plants from the same experiment, numbers below indicate measurements of individual roots or structures. Letters above distributions denote groups with no statistically significant differences between them (adjusted alpha = 0.05). Boxplots represent the median, quartiles, and whiskers represent the upper and lower range within alpha 0.05.

Overall, YFP-AIR9 driven by the *AIR9* promoter localized to every cell layer except the root cap in the meristematic zone. In the differentiation zone, YFP-AIR9 accumulated prominently in vasculature, but was also observed in epidermal cell layers (Figure 3A). Within the meristematic zone, YFP-AIR9 localized to the cell cortex in interphase cells (n > 100), to some microtubule structures during mitosis (described in more detail below), and to the division site when the phragmoplast contacted the cortex, similar to previous reports (Buschmann et al. 2015). YFP-AIR9 always co-localized with the preprophase band (100%, n = 30) and sometimes weakly accumulated at the metaphase spindle (44%, n = 4/9) and phragmoplast (46%, n = 12/26). YFP-AIR9 was not retained at the division site during metaphase (n = 0/9) or anaphase (n = 0/2). YFP-AIR9 rarely accumulated at the division site in early telophase (5%, n = 1/19). During late telophase or cytokinesis, it localized to the division site only after the phragmoplast contacted the cortex (100%, n = 7 Figure 4A, arrowheads). This dynamic localization of AIR9 to both microtubule structures and the cell cortex suggests that mechanisms beyond microtubule binding influence its localization during mitosis and cytokinesis.

**Figure 4.**
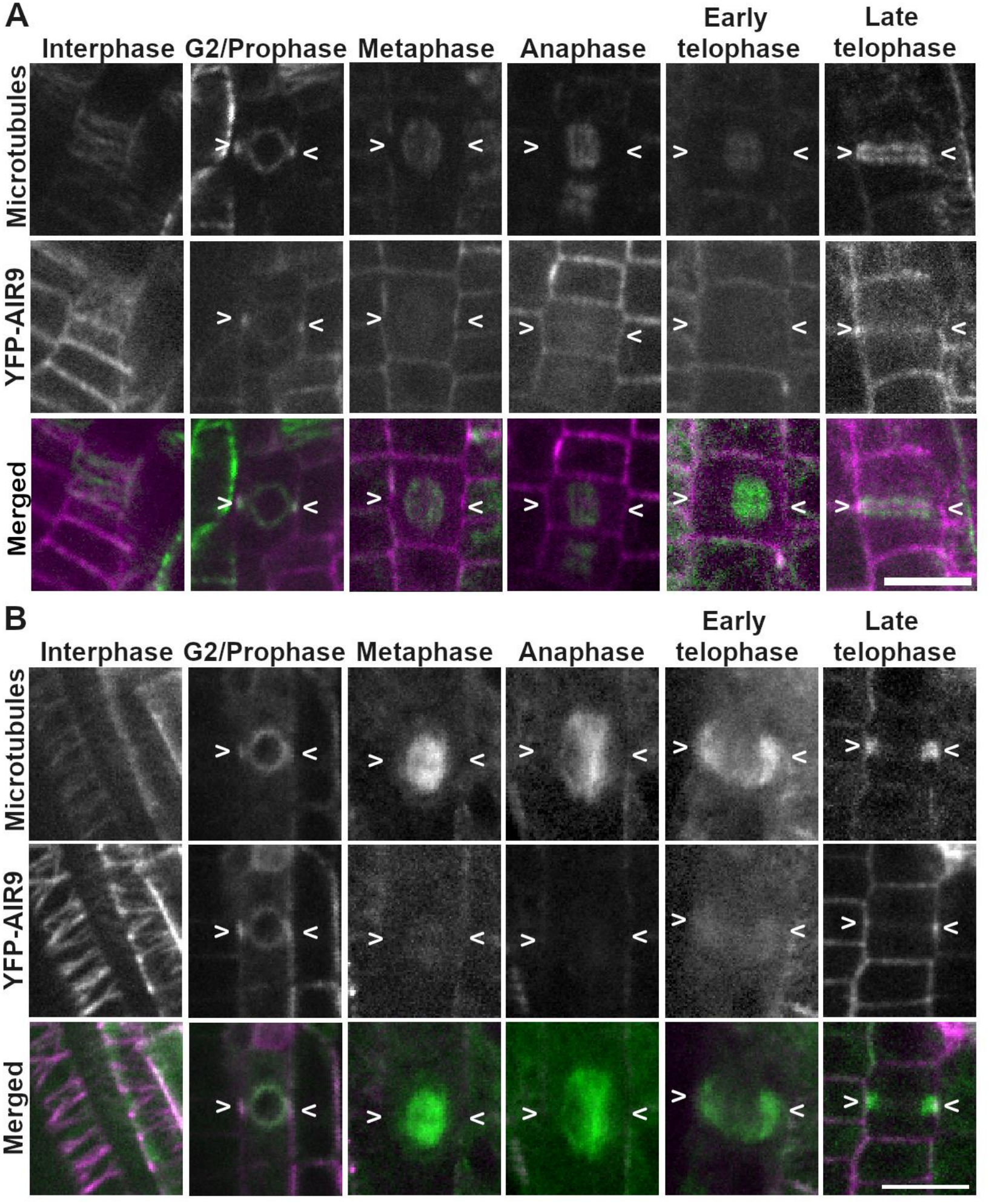
Representative full length AIR9 localization during the cell cycle in root cells. A) *pAIR9* driven YFP-AIR9 localization. B) *p35S* driven YFP-AIR9 localization. Each image in the panel is the same scale and the scale bar is 10 **μ**m. In the merged panels, microtubules are green and YFP-AIR9 is magenta. Arrowheads indicate the presumptive division site.

To assess whether overexpressing *AIR9* or limiting its expression to mitotically active cells would alter AIR9 localization or function, the constitutively active 35S promoter (*p35S:YFP-AIR9*) and the *pKnolle* promoters were used to drive *AIR9* coding sequence (*pKNOLLE:YFP-AIR9*). Instead of generating any overexpression phenotype, the *p35S:YFP-AIR9* construct rescued the *tan1 air9* double mutant phenotypes similar to the *pAIR9:YFP-AIR9* construct. Several independent lines rescued the defects of the *tan1 air9* mutant (Supplementary Figure 3). The majority of plants with uniform *p35S:YFP-AIR9* expression restored a wild-type phenotype to *tan1 air9* double mutants (98%, n = 71/72 individuals from 3 independently transformed lines). Further, localization of YFP-AIR9 driven by the *p35S* promoter was similar to native-promoter driven YFP-AIR9 during mitosis and cytokinesis with 100% co-localization with the PPB (n = 14/14), and accumulation at the division site when the phragmoplast contacted the cortex (n = 8/8, Figure 4B) rarely localizing to the division site during metaphase (25%, n = 1/4), and never during anaphase (n = 0/7) or early telophase (n = 0/6). Two notable differences between YFP-AIR9 localization from *pAIR9:YFP-AIR9* and *p35S:YFP-AIR9* were that overexpression of AIR9 1) led to its consistent co-localization with microtubules in interphase cells (n >100), and 2) resulted in expression in the root cap, which was not seen in the *pAIR9:YFP-AIR9* lines. Similarly, restricting expression of *AIR9* using the mitosis-specific promoter *pKnolle* also significantly rescued the *tan1 air9* double mutant phenotype (Supplementary Figure 4). Together, both overexpression and limiting *AIR9* expression to the meristematic mitotically active zone substantially rescued the *tan1 air9* double mutant phenotypes.

### Individual domains and several combined domains of AIR9 do not rescue the *tan1 air9* double mutant phenotypes

A previous study demonstrated that AIR9 protein contains three prominent domains: a disordered, basic, serine-rich domain we demonstrate below is a bona fide microtubule-binding domain (MBD_1-234_), a domain composed of six leucine-rich repeats (LRR_293-424_, amino acids 293-424) and a large C-terminal region containing eleven tandemly repeated sequences which was termed as A9-repeat domain (A9_489-1569_ amino acids 489-1569) with a coiled-coil domains at the C-terminal end (Figure 2) (Buschmann et al. 2006). The A9 repeat domain mediates protein interactions (Buschmann et al. 2015). To understand how these AIR9 domains function in Arabidopsis, we generated a set of truncation constructs containing various AIR9 domains fused with YFP driven by the *p35S* promoter.

We analyzed whether any individual domain could rescue the *tan1 air9* double mutant phenotype and observed that while their localization patterns were distinct, none rescued the *tan1 air9* double mutant (Figure 5A, Supplementary Figure 5). The microtubule binding domain AIR9-(MBD)_1-234_ localized to microtubules including the PPB and also accumulated in the nucleus, likely due to its small molecular weight. Due to its colocalization with microtubules in vivo, we tested its ability to bind microtubules in vitro (Figure 5B-D). Purified AIR9-(MBD)_1-234_ fused to GFP (GFP-AIR9-MBD) co-localizes with microtubules in vitro so we next assessed binding via microtubule cosedimentation with recombinant Maltose Binding Protein MBP-AIR9-(MBD)_1-234_. MBP-AIR9-(MBD)_1-234_ binds to microtubules in vitro with an apparent *K*_0.5_ value of 0.2363 **μ**M (Figure 5C, 95% confidence interval [CI], 0.1117 to 0.3609 **μ**M). The AIR9-LRR_244-478_ domain alone localized to the nucleus and the cytosol but neither to microtubules, the cell cortex, nor the division site (Figure 5A). Similar to the microtubule binding domain, the AIR9-(MBD+LRR) co-localized with microtubules. Two additional constructs were tested for localization and rescue: one containing 7 of the A9 repeats (AIR9-partialA9_449-1195_), and one containing the full A9 repeats and C-terminal coiled-coil domains (AIR9-(A9+CC)_449-1708_). Neither construct rescued the *tan1 air9* double mutant. However, their localization differed: AIR9-partialA9_449-1195_ was cytosolic only, while AIR9-(A9+CC)_449-1708_ accumulated at both the cell cortex and the cytosol. Despite accumulating at the cell cortex, AIR9-(A9+CC)_449-1708_ did not localize to the division site. These localization patterns are consistent with the A9 repeats and the coiled-coil domain mediating AIR9 accumulation at the cortex.

**Figure 5.**
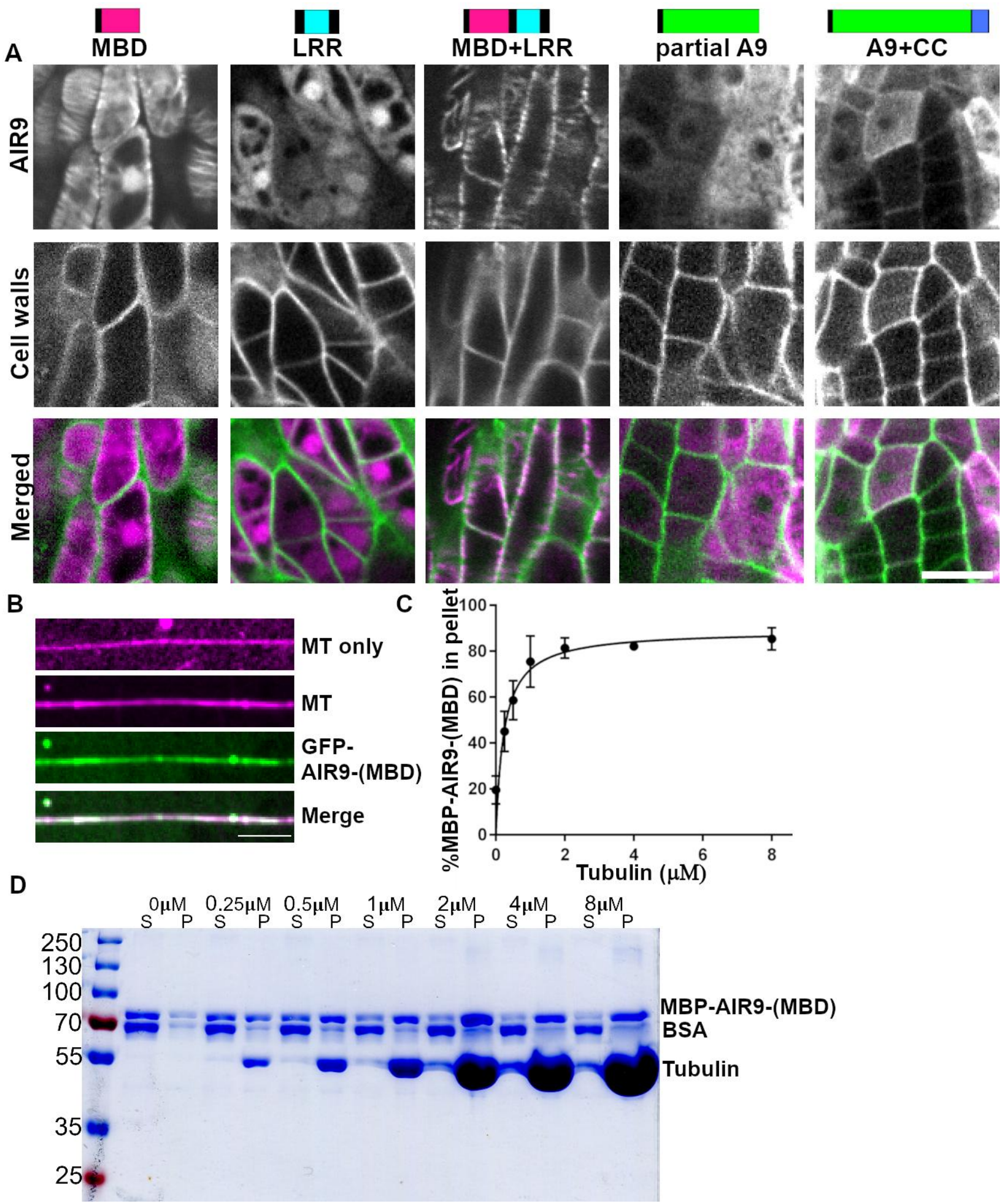
Individual domains do not rescue the *tan1 air9* double mutant and microtubule binding of AIR9-(MBD)_1-234_. A) AIR9 truncations encoding domains outlined (magenta in merged images) driven by the 35S promoter in *tan1 air9* root cells. Cell walls are stained with PI (green in merged image). B) Confocal images showing Rhodamine-labeled, taxol-stabilized microtubules (MT only) in buffer as a control (magenta); Rhodamine-labeled, taxol-stabilized MTs incubated with GFP-AIR9-(MBD)_1-234_ (green), and merged channel. C) Hyperbolic fit of microtubule spin-down assay showing the microtubule binding affinity of MBP-AIR9-(MBD)_1-234_ from three independent experiments, error bar is standard deviation. D) A representative coomassie brilliant blue stained SDS-PAGE gel from results of the microtubule spin down assay using 5 µg MBP-AIR9-(MBD)_1-234_ and from 0 to 8 µM tubulin. Scale bar, 10**μ**m.

### Testing microtubule co-localization in *AIR9* homologs from representative algae and protozoa

*AIR9-like* genes are absent from fungi and animals but are present in certain Viridiplantae: while Streptophyta have it, it is lacking from Chlorophytes. We were curious about the origin of eukaryotic *AIR9* homologs. Previous data revealed that the gene is present in several excavate organisms (including from genera *Trypanosoma*, *Leishmania* and *Trichomonas*) (Buschmann et al. 2007; May et al. 2012; Sinclair et al. 2021). Recent genome sequencing efforts showed that *AIR9* is also present in protists of the Amorphea (specifically in the family Apusomonadidae and supergroup Amoebozoa). Therefore, in the recent tree of eukaryotic organisms (Burki et al. 2020) the distribution of *AIR9* homologs is uneven. It is plausible that repeated losses of this ancient gene played a part in this patchy distribution.

The N-terminal MBD of Arabidopsis AIR9 is over 200 aa long and is predicted to be intrinsically disordered. The region is basic due to arginine and lysine residues, which may assist in binding the acidic C-terminal tails of tubulin (Wicker-Planquart et al. 2004), and is rich in serine and threonine residues, which are potential phosphorylation sites. The alignment of eukaryotic AIR9 proteins (using COBALT (Papadopoulos and Agarwala 2007)) shows that representative protists typically have small N-terminal extensions (from 30-53 aa, except *Thecamonas trahens* at *117 aa*) (Figure 6). However, the N-terminal region is typically larger in streptophytic algae from the genera *Chlorokybus, Mesostigma, Klebsormidium, Chara, Mougeotia, Mesotaenium* ranging from 77-178 aa. The N-terminal domain is 518-615 aa in early diverging land plants such as *Physcomitrium patens* and *Marchantia polymorpha*, while in the remaining land plants the length of the N-terminal region is more typically ∼300 aa). All plant and algal AIR9 proteins have intrinsically disordered N-terminal extensions that are basic and rich in serine and threonine residues (Figure 6A).

**Figure 6.**
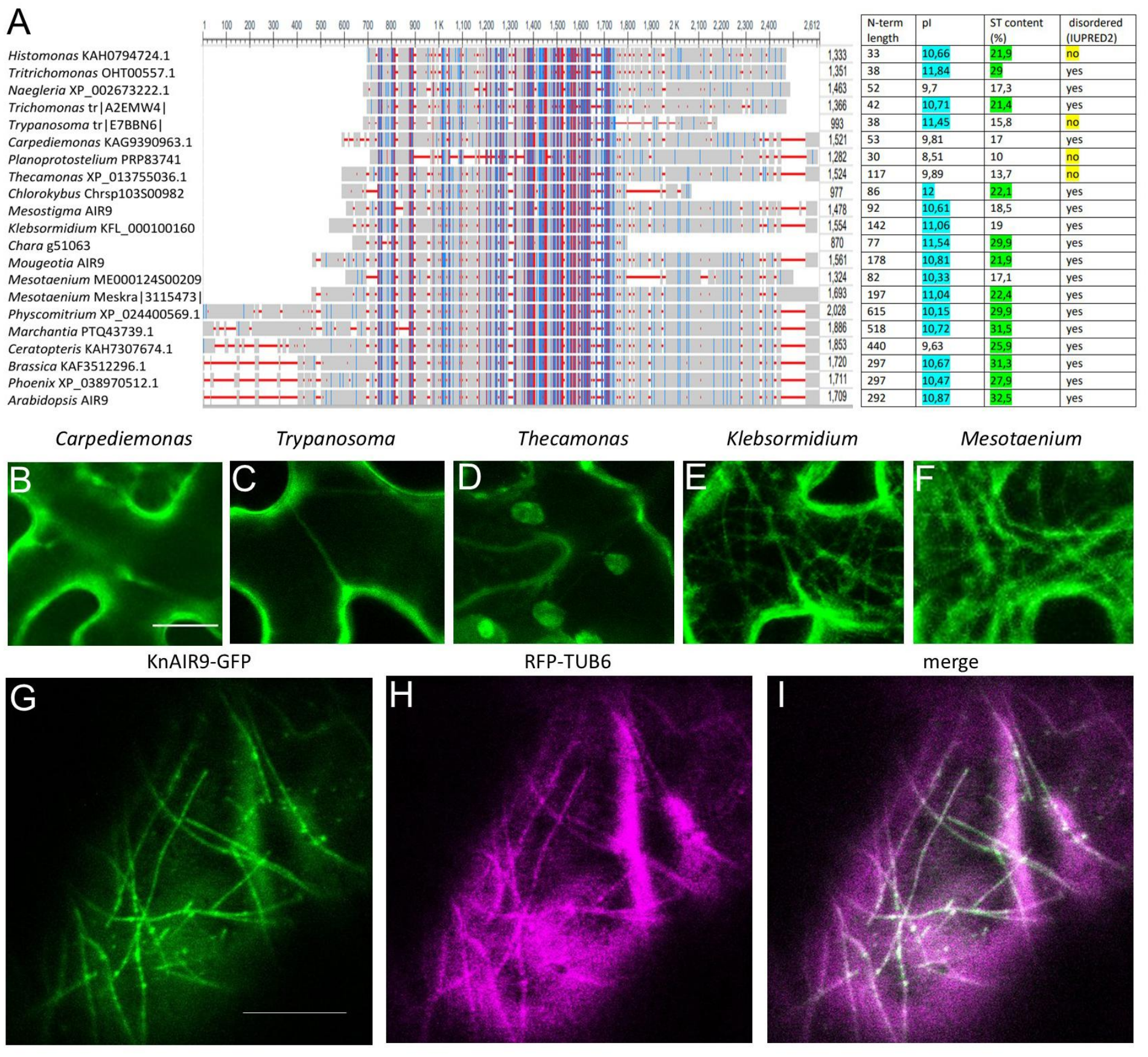
Sequence analyses of eukaryotic AIR9 proteins and *in vivo* testing of microtubule colocalization for selected proteins. A) The alignment shows that most protists have only small N-terminal extensions. However, larger regions are seen in streptophytic algae and the maximum length for N-terminal extensions is observed in early diverging land plants (*Physcomitrium patens*, *Marchantia polymorpha*). Red highlighting indicates highly conserved residues, blue indicates variable residues, and grey indicates lack of alignment. All algae have intrinsically disordered N-terminal regions, however, this is not always true for the protists. The streptophytic N-terminal extensions have a basic pI (>10 is indicated in cyan). Serine and threonine (ST) content >20% is indicated in green. (B-F) Transient expression of putative N-terminal binding regions of AIR9 proteins from protozoa and algae. The five tested organisms are: *Trypanosoma brucei* (full length as no significant N-terminal region), *Carpediemonas* (aa 1-53), *Thecamonas* (aa 1-117), *Klebsormidium* (aa 1-142), *Mesotaenium* (aa 1-197). (G-I) Co-localization of the full-length *Klebsormidium* AIR9 protein with RFP-labelled microtubules in *N.benthamiana.* Scale bars (B-F and G-I): 10μm.

We tested a selection of protozoan and algal sequences for microtubule colocalization using transient expression in *Nicotiana benthamiana* (Figure 6B-F). We focused on cloning and analysing the N-terminal domains, but two full length sequences were examined from *Trypanosoma brucei* and *Klebsormidium nitens*. The GFP-fusions of the protozoan AIR9 N-terminal extensions did not label filaments, nor did the full length TbAIR9 (Figure 6 C). However, the larger N-terminal extensions seen in representative algae did produce filamentous microtubule-like structures (Figure 6E,F). Indeed, the entire *Klebsormidium nitens AIR9* cDNA fused to *GFP* co-localized with microtubules labeled with *RFP-TUBULIN6* (Figure 6G-I).

### AIR9 lacking the N-terminal microtubule binding domain rescues the *tan1 air9* double mutant

Expressing *p35S:AIR9-(LRR+A9+CC)*_244-1708_ in *tan1 air9* double mutants rescued the mutant phenotypes including restoring longer root length, reducing cell file rotation, and reducing division plane positioning defects of the *tan1 air9* double mutant (Figure 7A-D). YFP-AIR9-(LRR+A9+CC)_244-1708_ typically did not co-localize with cortical microtubules including the PPB. However, it localized to the division site from metaphase until the end of cytokinesis (Figure 8). YFP-AIR9-(LRR+A9+CC)_244-1708_ rarely co-localized with the PPB (∼2%, n =2/83), but then was at the division site consistently in metaphase (95%, n =36/38), anaphase (94% n =15/16), early telophase before the phragmoplast touches the cortex (96% n = 49/51), and after the phragmoplast touches the cortex (100% n = 134/134). This consistent, early localization to the division site potentially suggests that the AIR9 microtubule-binding domain may be essential for removing AIR9 from the division site after PPB disassembly. In addition, the difference between YFP-AIR9-(A9+CC)_449-1708_ which localizes non-specifically to the cortex (Figure 5), and YFP-AIR9-(LRR+A9+CC)_244-1708_, which localizes to the division site (Figure 7), suggests that the LRR domain contributes to specific division site accumulation. The N-terminal microtubule binding domain is dispensable for tested functions, because YFP-AIR9-(LRR+A9+CC)_244-1708_ rescued the double mutant phenotypes.

**Figure 7.**
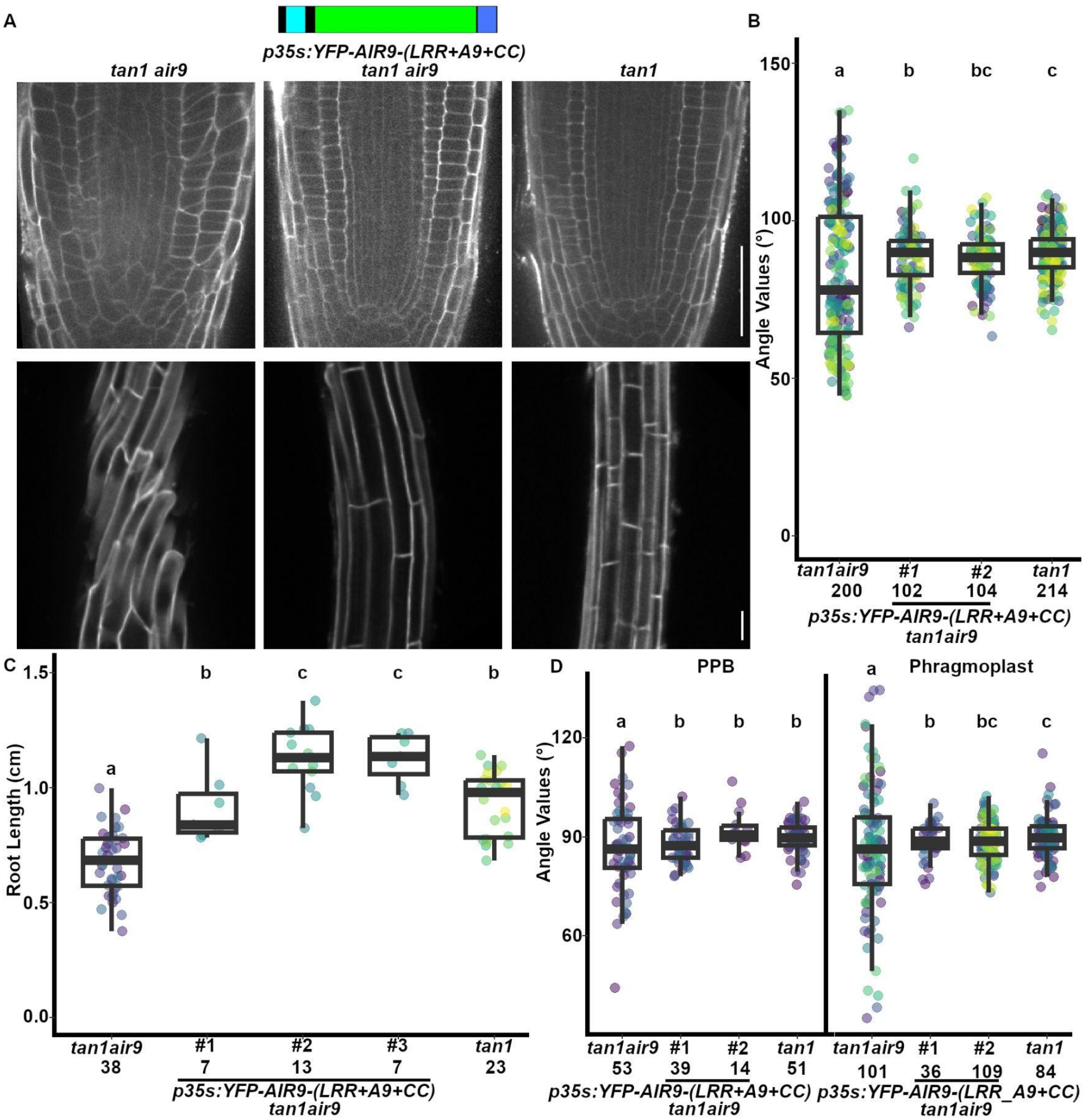
*p35S:YFP-AIR9-(LRR+A9+CC)* restores cell file rotation, root growth, and division plane positioning of the *tan1 air9* double mutant. A) Root meristematic zone (top) and differentiation zone (bottom). B) Cell file rotation angle values compared by Levene’s test with Bonferroni correction. Dots represent individual measurements, numbers below. C) Root length at 6 days after stratification compared with Welch’s pairwise t-test. D) PPB and phragmoplast angle measurements compared by Levene’s test with Bonferroni correction. Scale bars are 50 μm. Dots represent individual measurements, colors represent measurements from plants from the same experiment, numbers below indicate measurements of individual roots or structures. Letters above distributions denote groups with no statistically significant differences between them (adjusted alpha = 0.05). Boxplots represent the median, quartiles, and whiskers represent the upper and lower range within alpha 0.05.

**Figure 8.**
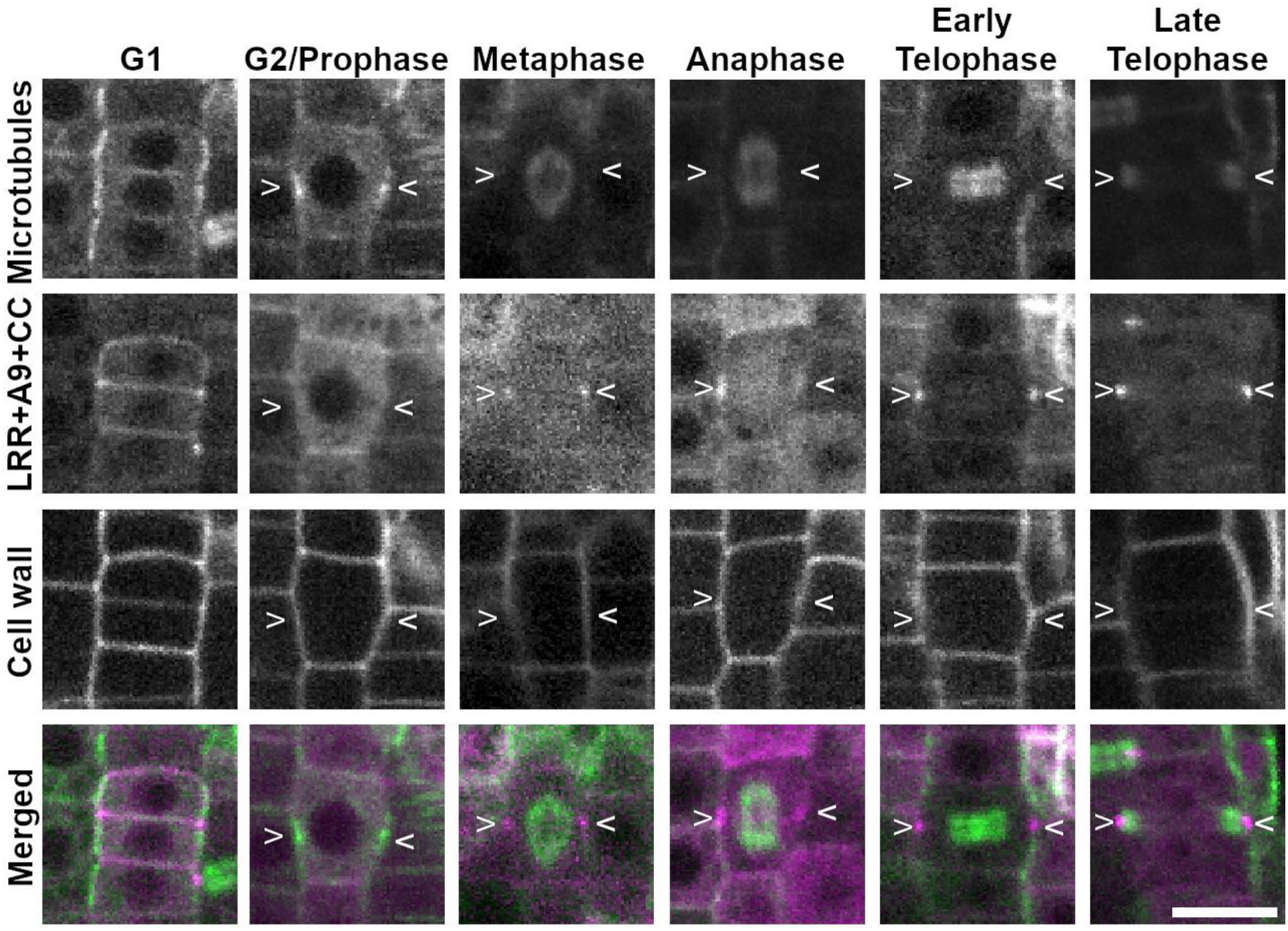
YFP-AIR9-(LRR+A9+CC) does not co-localize with PPBs but labels the division site from metaphase onwards in the meristematic zone cells of Arabidopsis roots and remains at the cell cortex after the completion of cytokinesis. Confocal images of root cells during the cell cycle.Top row microtubules (CFP-TUBULIN), Middle row (*p35S:YFP-AIR9-(LRR+A9+CC)*). The cell wall is stained with propidium iodide. Merged channel contains YFP-AIR9-(LRR+A9+CC) in magenta and microtubules in green. Arrowheads show the division site. All images are the same size, the scale bar is 10**μ**m.

## Discussion

Here we show that reintroduction of *AIR9* into *tan1 air9* double mutants rescues the double mutant phenotypes of short, twisted roots and division positioning defects. AIR9 co-localizes to the PPB, but is typically absent from the division site from metaphase until the end of telophase, when the phragmoplast contacts the cortex. At that time, AIR9 accumulates at the division site and then remains at the cortex, similar to previous reports of AIR9 localization in both tobacco cultured cells and *Arabidopsis thaliana (Buschmann et al. 2006, 2015)*.

Examination of each domain individually expressed in *tan1 air9* double mutants showed that no singular domain was sufficient to perform the AIR9 functions required to rescue the *tan1 air9* double mutant. However, the combination of the leucine rich repeat, the A9 repeats, and the coiled-coil (LRR+A9+CC)_244-1708_ domains substantially rescued the double mutant phenotype. Fascinatingly, this construct showed little co-localization with microtubules including the PPB, but localized to the division site from metaphase onward. This early and aberrant accumulation of AIR9 at the division site was similar to the early telophase accumulation of AIR9 at the division site in brefeldin A treated tobacco cultured cells (Buschmann et al. 2015). Perhaps this aberrant early accumulation in both cases is due to failure to remove AIR9 from the division site. This removal may potentially be driven by a combination of activities provided by the microtubule-binding domain, as indicated by our results, and endomembrane trafficking, as indicated by accumulation of AIR9 at the division site after brefeldin A treatment (Buschmann et al. 2015; Rodriguez-Furlan et al. 2019). The restoration of wild-type growth to *tan1 air9* double mutant plants expressing this early-division-site-accumulating AIR9-(LRR+A9+CC)_244-1708_ suggests that a critical function of AIR9 is mediated by its division-site accumulation. Protein-protein interactions are also strongly implicated, since this C-terminal part of the AIR9 protein contains domains essential for interaction with other proteins including the minus-end directed kinesin KCBP, which also localizes continuously to the division site in Arabidopsis (Buschmann et al. 2015). However, we show here that the A9 repeats domain that mediates KCBP interaction is not sufficient to recruit AIR9 to the division site. It is also unlikely that TAN1 recruits AIR9 to the division site, because these proteins likely do not interact in plants. Together, this suggests that yet unknown proteins promote division site localization of AIR9 independent of the PPB.

The *AIR9* gene is conserved in plants, and also found in some protists, including *Trypanosoma brucei,* an important human pathogen (Buschmann et al. 2007; May et al. 2012). Although the trypanosome *AIR9* homolog *TbAIR9* does not encode an obvious microtubule-binding N-terminal domain, the TbAIR9 protein co-fractionates with tubulin and co-localizes with highly stable subpellicular microtubules but not spindles or the flagella. While depletion of *TbAIR9* did not alter the subpellicular microtubule array, *TbAIR9* was required for both cytokinesis and nuclear positioning (May et al. 2012). In addition, TbAIR9 interacts with a coiled-coil protein called Posterior and Ventral Edge protein 1 (PAVE1) (Sinclair et al. 2021), which localizes to the posterior subpellicular array and is also required for timely and correctly positioned cytokinesis (Hilton et al. 2018). TbAIR9 is required to maintain PAVE1 in the posterior position within *T. brucei* subpellicular microtubule arrays (Sinclair et al. 2021). We showed here that the N-terminal region of the Arabidopsis AIR9-(MBD)_1-234_ is sufficient for direct microtubule binding in vitro, and co-localization with microtubules in vivo. The microtubule-binding domain of AIR9 has a K_0.5_ microtubule affinity of ∼0.2 μM, which is ∼5-fold tighter than TAN1 and MAP65-1 microtubule-binding affinity (Tulin et al. 2012; Martinez et al. 2020). Instead, it is more similar to other microtubule binding proteins, such as the microtubule-binding ciliary protein Enkurin domain containing 1 (Tiryaki et al. 2022)) and kinesin-1 (Seeger and Rice 2010). The relatively low K_0.5_ values suggest a fairly high affinity for microtubules mediated by this N-terminal domain. Whether TbAIR9 directly or indirectly interacts with microtubules in vitro is not yet known. This is an especially interesting question to address since it lacks the N-terminal microtubule-binding domain while still co-localizing with microtubules in *T. brucei*. Indeed, full length TbAIR9 did not co-localize with microtubules when expressed in *N. benthamiana* (Figure 6). It is plausible that protein-protein interactions facilitate microtubule localization in *T. brucei (Sinclair et al. 2021)*.

To better understand the role of microtubule binding in AIR9 proteins we aligned a set of predicted AIR9 protein sequences from protists, algae and land plants. We found that protozoan AIR9 sequences have small N-terminal domains. In our transient expression experiments these do not enable microtubule co-localization in *N. benthamiana*. However, middle-sized N-terminal extensions in several streptophytic algae appear to be intrinsically disordered, similar to *Arabidopsis* AIR9 (Figure 6 and Supplementary Figure 6). These N-terminal regions co-localize with microtubules in *Klebsormidium* (an early branching streptophyte) as well as in a member of the sister to land plants (*Mesotaenium*; Zygnematophyceae). The results suggest that in the streptophyte clade of organisms microtubule binding may be an important feature of AIR9. The N-terminal microtubule binding region is typically larger in land plants (while retaining its essential features: disordered, basic, with serine and threonine), which emphasizes its potential importance to these organisms, although it is not essential for division positioning or root growth in the *tan1 air9* double mutant (Figure 7).

AIR9 may have functions beyond division plane positioning and root growth in Arabidopsis. Tracheary cells are the cells within the xylem that, upon maturity, will transport water and minerals. The proper formation of tracheary cells depends on microtubule-directed secondary cell wall synthesis (Turner et al. 2007; Oda and Fukuda 2012). AIR9 plays a key role in shaping tracheary cell architecture in Arabidopsis cell-culture suspensions: both knockdown and overexpression generate altered secondary cell wall patterns (Derbyshire et al. 2015). Consistently, expression of YFP-AIR9 with its native promoter generated obvious YFP-AIR9 accumulation in the vasculature. In the future, it would be interesting to determine whether AIR9 microtubule binding or protein interactions influence the formation of secondary cell wall thickenings.

As algae do not have tracheary elements the question remains what exact function the AIR9 microtubule binding region may have in these organisms. It is tempting to speculate that AIR9 microtubule binding may contribute to overall robustness of cytokinesis – a feature that is rather difficult to measure. As much as is known today, *Klebsormidium* species do not form PPBs (Buschmann and Zachgo 2016). Functional analyses of *AIR9* will be required to explore the role of the MBD and other domains in AIR9 from streptophytic algae.

## Materials and Methods

### Plant material

Both Landsberg *erecta* (L*er*) and *Columbia* (Col-0) ecotypes were used in this study. The Col-0 ecotype may contain some Wassilewskija-2 (Ws-2) admixture, as described (Shao et al. 2016). The *TAN1* (At3g05330) mutant alleles are *tan-csh* (L*er*) and *tan-mad* (Col-0), as previously described (Walker et al. 2007). Similarly, the *AIR9* (At2g34680) mutant alleles are *air9-31* (L*er*) and *air9-5* (Col-0), as previously described (Buschmann et al. 2015). Both the L*er tan-csh air9-31* double mutant and Col-0 *tan-mad air9-5* were used in this study (Mir et al. 2018). For simplicity, we refer to mutants from either background as *tan1 air9* double mutants in the text. Plants used as controls always come from the same ecotype. Rescue experiments were performed using T2 or T3 transformants from at least two independent events.

### Plant growth conditions

Arabidopsis seeds were surface sterilized and planted on square plates containing one-half-strength Murashige and Skoog (1/2 MS) medium (Murashige and Skoog 1962) and 0.8 % (w/v) agar (Fisher Scientific). Plates were incubated for 3-5 days at 4-8°C in the dark to promote synchronous germination, and then plants were grown vertically under 16 h white light (∼100 µE*m^-2^s^-1^), 8 h dark in a growth chamber or growth room. The growth room temperature was 24°C during the day and 18°C during the night, while the growth chamber maintained constant temperature at 22°C. These two conditions were used in separate experiments, and the control plants (*tan1* single mutants and *tan1 air9* double mutants) were always grown on the same plates for comparison. Root lengths were measured after 6 days after stratification. After measuring root lengths, seedlings were screened by microscopy for fluorescent signals to distinguish between plants expressing the transgene or non-transformed siblings. Root length was measured in Fiji and plotted in either GraphPad Prism or R. Whole plants were transplanted into soil, and subsequently genotyped, or genotyped directly after the experiment.

### DNA extraction and genotyping

Genomic DNA was extracted from three leaves of approximately 4-week-old *Arabidopsis* plants or whole seedlings using the CTAB method (Clarke 2009) without phenol. Genotyping was subsequently performed using the primers listed in Supplementary Table 1.

### Confocal Microscopy

Images were acquired using an inverted Nikon Ti with motorized stage (ASI Piezo) and spinning-disk confocal microscope (Yokogawa W1) using either 20X (0.75 NA), 60X water-immersion objective lens (1.2 NA), or 100X (1.45 NA) oil-immersion lens. Two cameras, Hamamatsu EM-CCD 9100c and Andor iXon 888, were used. Propidium iodide and mScarlet were excited at 561nm and collected at 620nm/40nm, YFP was excited at 514nm and collected at 540/30nm and CFP fusions were excited at 445nm and collected at 480/40 nm respectively. Samples were loaded onto a slide with water. For Figure 6, *N. benthamiana* Images were acquired using a Leica STELLARIS 8 confocal laser scanning microscope equipped with a 40X water-immersion objective lens (NA 1.1). GFP was excited at 488 nm and emission was collected at 500–550 nm, and RFP was excited at 561 nm and emission was collected at 580–650 nm, using HyD detectors in sequential scanning mode.

### Mathematical modeling

Arabidopsis plants expressing *CFP-TUBULIN* were grown on vertical plates for 8 days, as described above. Roots were stained with propidium iodide to outline cell walls and epidermal, root cap, and cortex cells with PPBs were imaged. 0.2 micron Z-stacks were used to capture the entire cell, extracting the outline using trainable Weka segmentation in FIJI (Schindelin et al. 2012; Arganda-Carreras et al. 2017). The cell wall and PPB binary files were manually corrected and the cell surface was assembled using the 3D Viewer in FIJI, and exported as a stl file. Surface Evolver (Brakke 1992) was used to generate a mathematical model of the cell shape, and gradient descent was used to predict division planes based solely on geometry. Eigenvectors were used to calculate abnormality indexes as previously described (Martinez et al. 2018).

### Co-Immunoprecipitation and Immunoblots

6-week-old *N. benthamiana* leaves were transiently transformed by *Agrobacterium tumefaciens* (GV3101) to express *p35S:YFP-AIR9, p35S:mScarlet, p35S:YFP-POK1C* and *p35S:mScarlet-TAN1*. Two days after infiltration, leaves were frozen in liquid nitrogen. The CoIP assay was performed as described (Ahmad et al. 2026) with the following modifications: IP time was increased to 3 hours, using 20 µL of ChromoTek RFP-Trap® Magnetic Agarose beads. Further, a 7.5% SDS-PAGE gel was used to separate proteins that were wet-transferred to a 0.45 µm PVDF membrane. The membrane was blocked with 5% fat-free milk in 1X TBST for 1 hour at room temperature, incubated with primary antibody (1:1000 GFP Rabbit Monoclonal Antibody Cell Signaling #2956, and 1:2000 RFP Rabbit Polyclonal Rockland 600-401-379) overnight at 4-8°C. The membrane was washed 3 times with 1XTBST for 10 mins, incubated with secondary antibody conjugated with horseradish peroxidase (1:4000 Goat anti-rabbit IgG, polyclonal antibody Enzo ADI-SAB-300) for 1 hour at room temperature, and washed 3 times with 1XTBST for 10 minutes. Every incubation and wash was completed on a rocker at a low setting. The membrane was imaged on a BioRad ChemiDoc with equal ratios of Clarity Western Peroxide Reagent and Clarity Western Luminol/Enhancer Reagent (BioRad).

### PPB and phragmoplast angle, and cell file rotation measurements

The angles of PPBs, phragmoplasts, and cell walls were measured in the roots of *tan1 air9* double mutant plants expressing *CFP-TUBULIN* or *mScarlet-MAP4* to identify mitotic structures and cell peripheries. Angles were measured from the left hand side towards the center of the structure (the midline). Cell file rotation was measured from the upper left junction of cells in the root differentiation zone, as identified by root hairs. Prism (GraphPad), R (Wickham 2016), Google sheets (Google), and Excel (Microsoft Office) were used to perform statistical analyses and to plot data. Levene’s tests were used to compare variances with Bonferroni correction as needed.

### Constructs and Plant Transformation

The *AIR9* native promoter and 3’UTR sequence was amplified from Col-0 plants. For the AIR9 native promoter construct, the AIR9 promoter, EYFP-AIR9, and AIR9 3′ UTR fragments were PCR-amplified and assembled using NEBuilder HiFi DNA Assembly (New England Biolabs) into pCAMBIA1300, which was linearized with HindIII and BamHI.For *p35S-YFP-AIR9* and other truncation constructs, coding sequences were amplified and cloned into the entry vector pDONR207 by BP recombination reaction. Entry vectors were delivered into the destination vector pEarlyGate104 by LR recombination reaction, which contains the *p35S* promoter, *OCS* terminator, and adds *YFP* coding sequence to the 5’ end to generate YFP fused to the N-terminus of the resulting proteins. Plasmids were confirmed by sequencing. Primers for genotyping and plasmid construction are listed in Supplementary Table 1. The *tan1 air9* double mutants were transformed by dipping (Clough and Bent 1998) and transformants were selected on 15 μg/mL glufosinate (Basta). After growth on vertical plates, transformants were screened by microscopy and transferred to soil and allowed to self.

The full length *Trypanosoma* AIR9 was amplified from cDNA.The N-terminal fragments for *Carpediemonas (aa 1-53), Thecamonas (aa 1-117), Klebsormidium (aa 1-142), Mesotaenium (aa 1-197)* were synthesized by Azenta (Leipzig, Germany), and the full-length *Klebsormidium* AIR9 cDNA by BioCat (Heidelberg, Germany). All sequences were cloned using a gateway system (Thermo Fisher Scientific) into the binary vector GFP-N-Bin (Chan et al. 2003). Plasmids were verified by sequencing and subsequently transformed into *Agrobacterium tumefaciens.*Transient plant transformation of *Nicotiana benthamiana* was achieved as described earlier (Sparkes et al. 2006).

### Bioinformatic analyses

The following AIR9 homologues were used for the bioinformatic analysis: *Histomonas meleagridis* KAH0794724.1; *Tritrichomonas foetus* OHT00557.1; *Naegleria gruberi* XP_002673222.1; *Trichomonas vaginalis* tr|A2EMW4|; *Trypanosoma brucei* tr|E7BBN6|; *Carpediemonas membranifera* KAG9390963.1; *Planoprotostelium fungivorum* PRP83741; *Thecamonas trahens* XP_013755036.1; *Chlorokybus atmophyticus* Chrsp103S00982; *Mesostigma viride* AIR9; *Klebsormidium nitens* KFL_000100160; *Chara braunii* g51063; *Mougeotia spec*. CCAC0197 AIR9; *Mesotaenium endlicherianum* ME000124S00209; *Mesotaenium kramstae* Meskra|3115473|; *Physcomitrium patens* XP_024400569.1; *Marchantia polymorpha* PTQ43739.1; *Ceratopteris richardii* KAH7307674.1; *Brassica cretica* KAF3512296.1; *Phoenix dactylifera* XP_038970512.1; *Arabidopsis thaliana* AIR9 (Ler).

Protein alignments were produced and visualized using COBALT (Papadopoulos and Agarwala 2007). Intrinsically disordered proteins were predicted using IUPRED2 (Mészáros et al. 2018). AlphaFold predictions were based on the methods described in (Jumper et al. 2021).

### Protein expression

Full-length and truncated AIR9 coding sequences were amplified and cloned into expression vector pET His6 MBP TEV LIC cloning vector (Plasmid #29656, Addgene) and pET MBP-GFP LIC cloning vector (Plasmid#29750, Addgene) by following LIC cloning protocol from Addgene website. The expression constructs were transformed and expressed in *Escherichia coli* Rosetta (DE3) strain (Novagen). The recombinant proteins were purified using amylose resin (New England BioLabs) according to the manufacturer’s instructions.

### Microtubule co-sedimentation

A microtubule-binding assay kit was used to assess MBP-AIR9-(MBD)_1-234_ microtubule binding in relation to positive and negative controls, according to manufacturer conditions (Cytoskeleton; MK029). To calculate K_0.5_, 5 µg MBP-AIR9-(MBD)_1-234_ was tested for co-sedimentation with polymerized microtubules ranging in concentration from 0 to 8 µM Tubulin. The molecular weight of maltose binding protein (MBP) is 42.5 kDa, AIR9-(MBD)_1-234_ is 24.3 kDa leading to a ∼70 kDa fusion protein.

### Accession Numbers

Sequence data from this article can be found in the GenBank/EMBL data libraries under accession numbers DQ631804.1 (*TAN1*), DQ291137.1 (*AIR9*), *Histomonas meleagridis* KAH0794724.1; *Tritrichomonas foetus* OHT00557.1; *Naegleria gruberi* XP_002673222.1; *Trichomonas vaginalis* tr|A2EMW4|; *Trypanosoma bruce*i tr|E7BBN6|; *Carpediemonas membranifera* KAG9390963.1; *Planoprotostelium fungivorum* PRP83741; *Thecamonas trahens* XP_013755036.1; *Chlorokybus atmophyticus* Chrsp103S00982; *Mesostigma viride* AIR9; *Klebsormidium nitens* KFL_000100160; *Chara braunii* g51063; *Mougeotia spec*. CCAC0197 AIR9; *Mesotaenium endlicherianum* ME000124S00209; *Mesotaenium kramstae* Meskra|3115473|; *Physcomitrium patens* XP_024400569.1; *Marchantia polymorpha* PTQ43739.1; *Ceratopteris richardii* KAH7307674.1; *Brassica cretica* KAF3512296.1; *Phoenix dactylifera* XP_038970512.1.

## Acknowledgments

We thank Marina Ibrahim (UCR) for help with genotyping. We thank Dr. William Bodeen (Nikon) for replacing our spinning disk confocal system camera. We thank Professor Kenneth Brakke (Susquehanna University) for help with Surface Evolver. We thank Professor Fedor Karginov (UCR) for the use of his BioRad ChemiDoc and nanodrop.

## Author Contributions

Conceived and designed the analysis: H.L., C.G.R.. Collected the data: H.L., L.A.A., C.H., A.Q., B.A., M. D., R.K., E.D., A. C., C.G.R., S.K., H.B, K.B., P.D., M.A.N., Contributed data or analysis tools: H.B. Performed the analysis: H.L., L.A.A., C.H., A.Q., B.A., M.D., R.K., A.C., C.G.R.. Wrote the paper: C.G.R., H.L. Revised and reviewed the paper: All authors reviewed the paper. Funding acquisition: C.G.R. NSF2426623, NSF1942734, NSF2131271, C.H. NSF-REU 2051131, M.D. and A.C. UCR Minigrant, K.B. DFG (Deutsche Forschungsgemeinschaft) BU2955/1-2 and BU2955/5-1 within SPP2237 and H.B. BU2301/6-1 also within SPP2237.

---

**Supplementary Figure 1.**
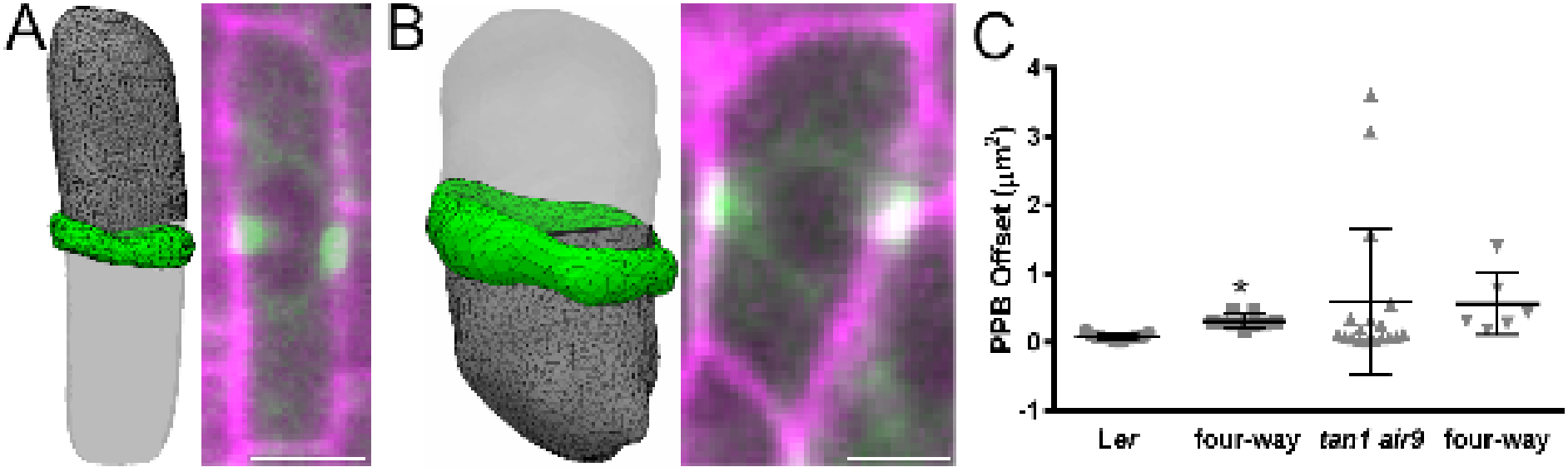
Samples with and without four-way junctions in L*er* and *tan1 air9* double mutant cells. A) Example of L*er* PPB near a neighboring cell wall (right-hand side) with a PPB offset of 0.305 and abnormality index of 0.172. Scale bar, 5**μ**m. B) Example of *tan1 air9* double mutant PPB near a neighboring cell wall with a PPB offset of 0.3145 and abnormality index of 0.024. Scale bar, 5**μ**m. C) PPB offsets are significantly higher in L*er* cells avoiding the formation of a four-way junction, indicated by the grey asterisk above four-way (L*er* no four-way, n=15; L*er* four-way, n=9, Mann-Whitney test). In contrast, PPB offsets showed no significant difference in *tan1 air9* double mutant cells avoiding the formation of a four-way junction (*tan1 air9* no four-way, n=18; *tan1 air9* four-way, n=6; Mann-Whitney test).

**Supplementary Figure 2:**
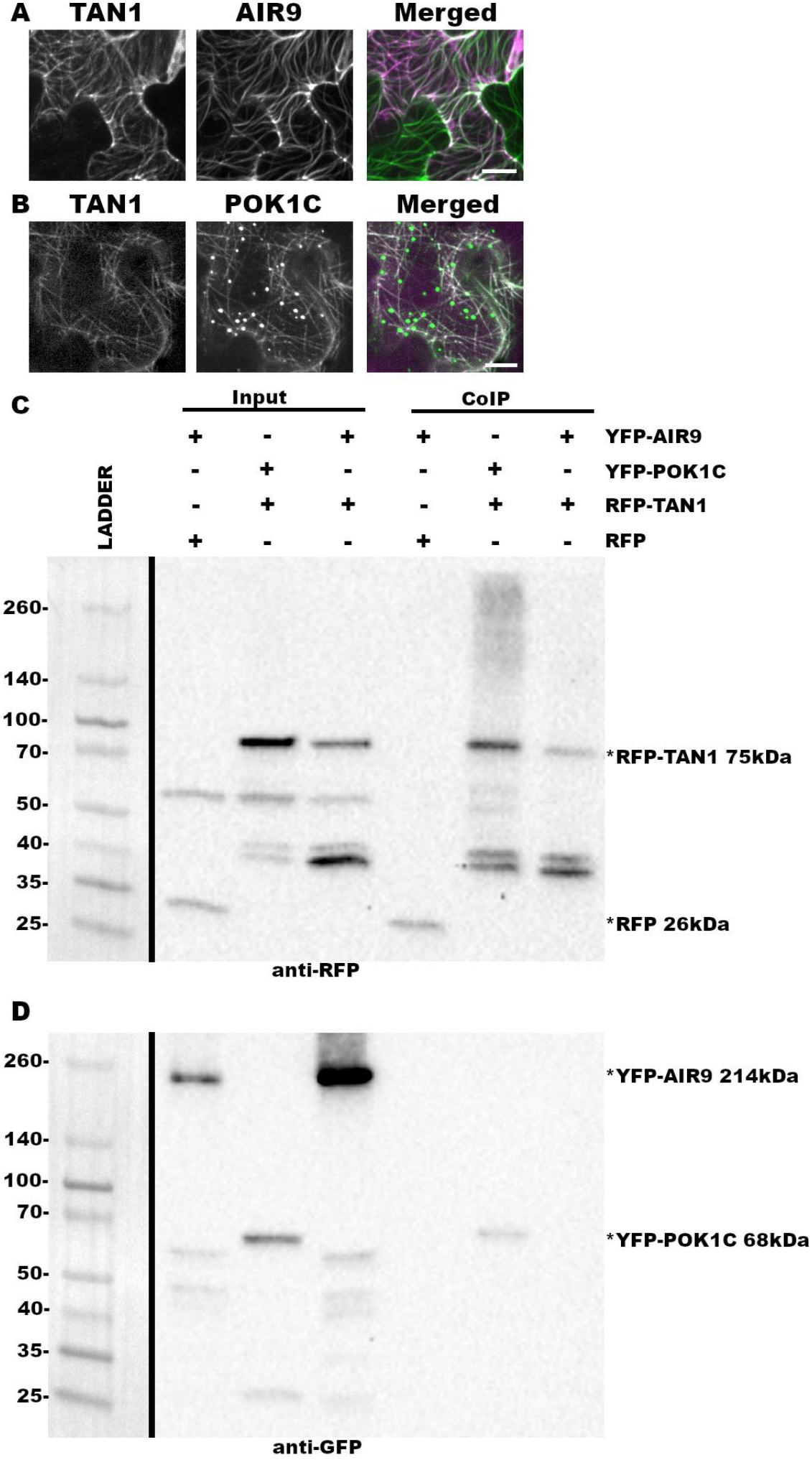
TAN1 and AIR9 do not interact in *N. benthamiana*. A) RFP-TAN1 and YFP-AIR9 localize as filaments when transiently expressed. Merged image green is YFP-AIR9, magenta is RFP-TAN1. B) RFP-TAN1 localizes as filaments while the C-terminal end of POK1, YFP-POK1C, localizes both as puncta and filaments when transiently expressed. Merged image, green is YFP-POK1C and magenta is RFP-TAN1. Scale bar is 15**μ**m. C, D) Co-Immunoprecipitation of RFP-TAN1, YFP-POK1C and YFP-AIR9 from *N. benthamiana*. Inputs are on the left, while Co-IPs are on the right. RFP-TAN1 interacts with YFP-POK1C but does not interact with YFP-AIR9. Inputs and Co-IPs were immunoblotted with C) anti-RFP antibodies and D) anti-GFP/YFP antibodies. The ladder is on the far left, and the predicted size of proteins are indicated on the right hand side of the immunoblots. Representative blots from 3 independent experiments are shown.

**Supplementary Figure 3:**
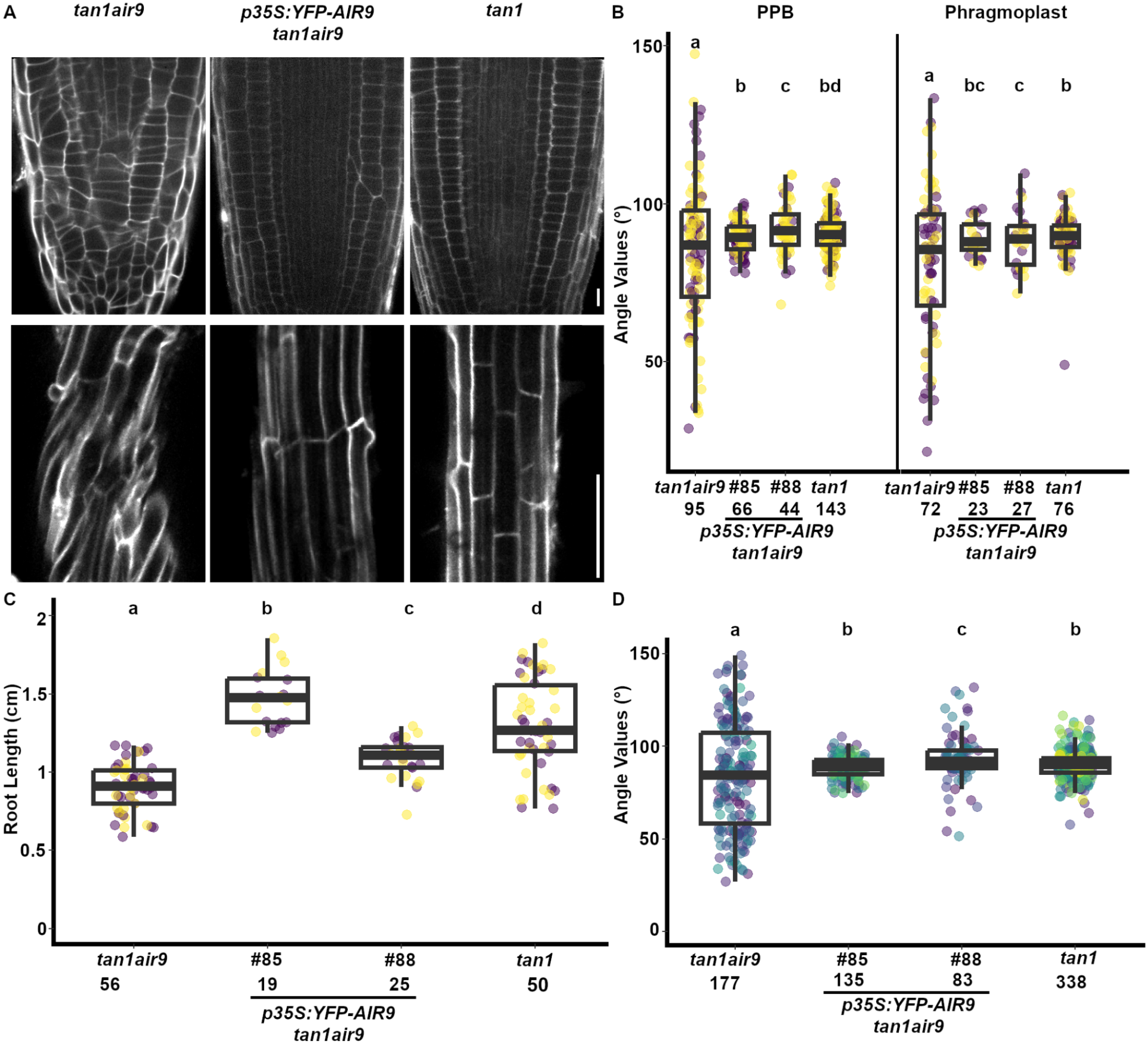
*p35S:YFP-AIR9* rescues the *tan1 air9* double mutant phenotypes. A) Root cell walls were stained with propidium iodide in *tan1 air9* double mutant (left), *p35S:YFP-AIR9* in *tan1 air9* double mutant (middle) and *tan1* single mutant (right). Meristematic zone (top), scale bar = 10 μm, differentiation zone (bottom), scale = 30 μm. B) PPB and phragmoplast angle measurements compared by Levene’s test with Bonferroni correction. C) Root-length measurements from 6 days after stratification were compared by Welch’s pairwise t-test. D) Cell file rotation angles compared by Levene’s test with Bonferroni correction. Dots represent individual measurements, colors represent measurements from plants from the same plate, numbers below indicate measurements of individual roots or structures. Letters above distributions denote groups with no statistically significant differences between them (adjusted alpha = 0.05). Boxplots represent the median, quartiles, and whiskers represent the upper and lower range within alpha 0.05.

**Supplementary Figure 4.**
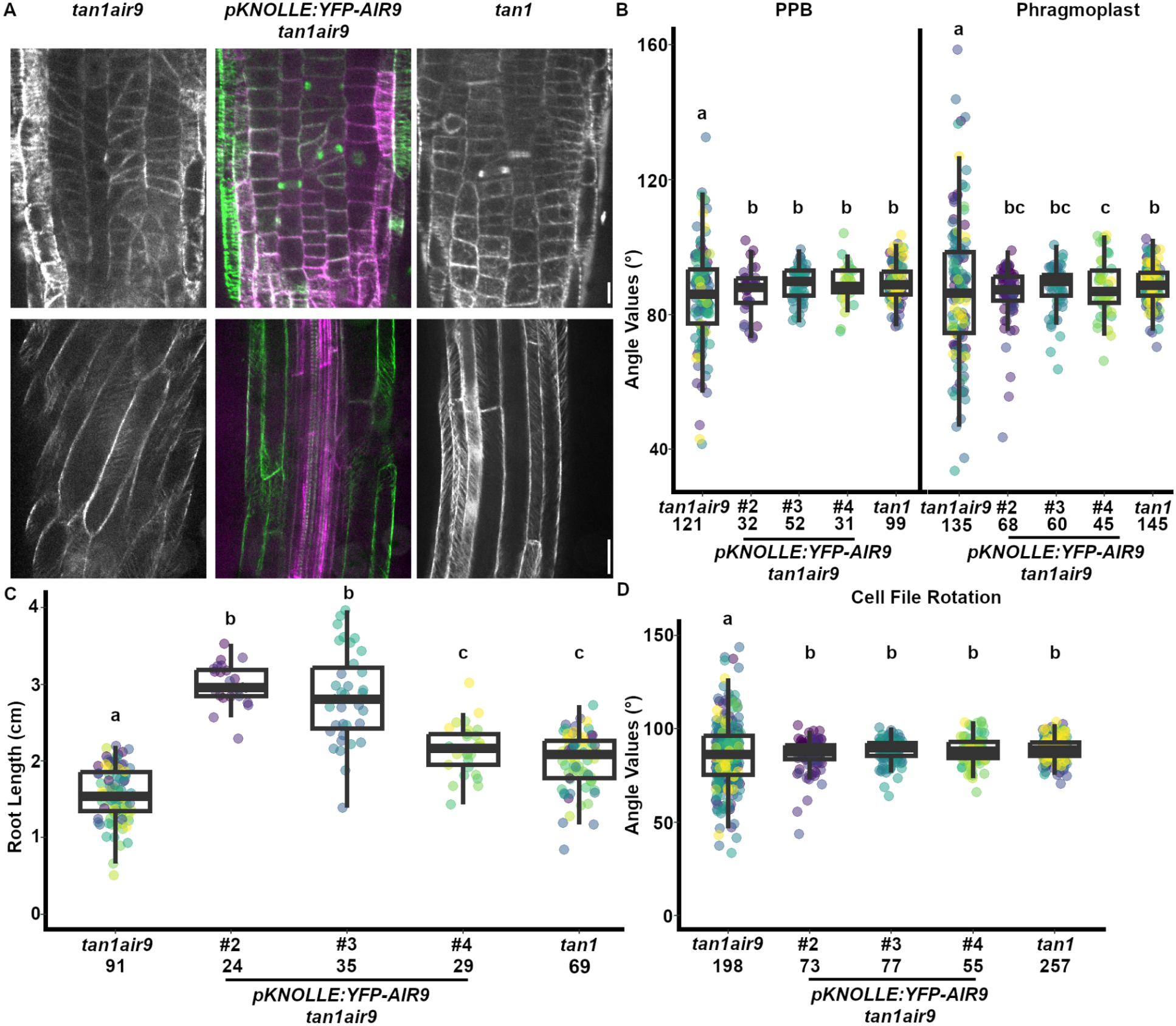
*pKNOLLE:YFP-AIR9* restores root growth, cell file rotation and division plane positioning in *tan1 air9* double mutants. A) Roots expressing the microtubule marker *mScarlet-MAP4* in *tan1 air9* double mutant (left), middle is *pKNOLLE:YFP-AIR9* in the *tan1 air9* double mutant (YFP-AIR9 false-colored magenta, mScarlet-MAP4, green) and *tan1* single mutant (right). Meristematic zone (top), scale bar = 10 μm, differentiation zone (bottom), scale = 30 μm. B) PPB and phragmoplast angle measurements compared by Levene’s test with Bonferroni correction. C) Root-length measurements from 6 days after stratification were compared by Welch’s pairwise t-test.D) Cell file rotation angles compared by Levene’s test with Bonferroni correction. Dots represent individual measurements, colors represent measurements from plants from the same plate, numbers below indicate measurements of individual roots or structures. Letters above distributions denote groups with no statistically significant differences between them (adjusted alpha = 0.05). Boxplots represent the median, quartiles, and whiskers represent the upper and lower range within alpha 0.05.

**Supplementary Figure 5:**
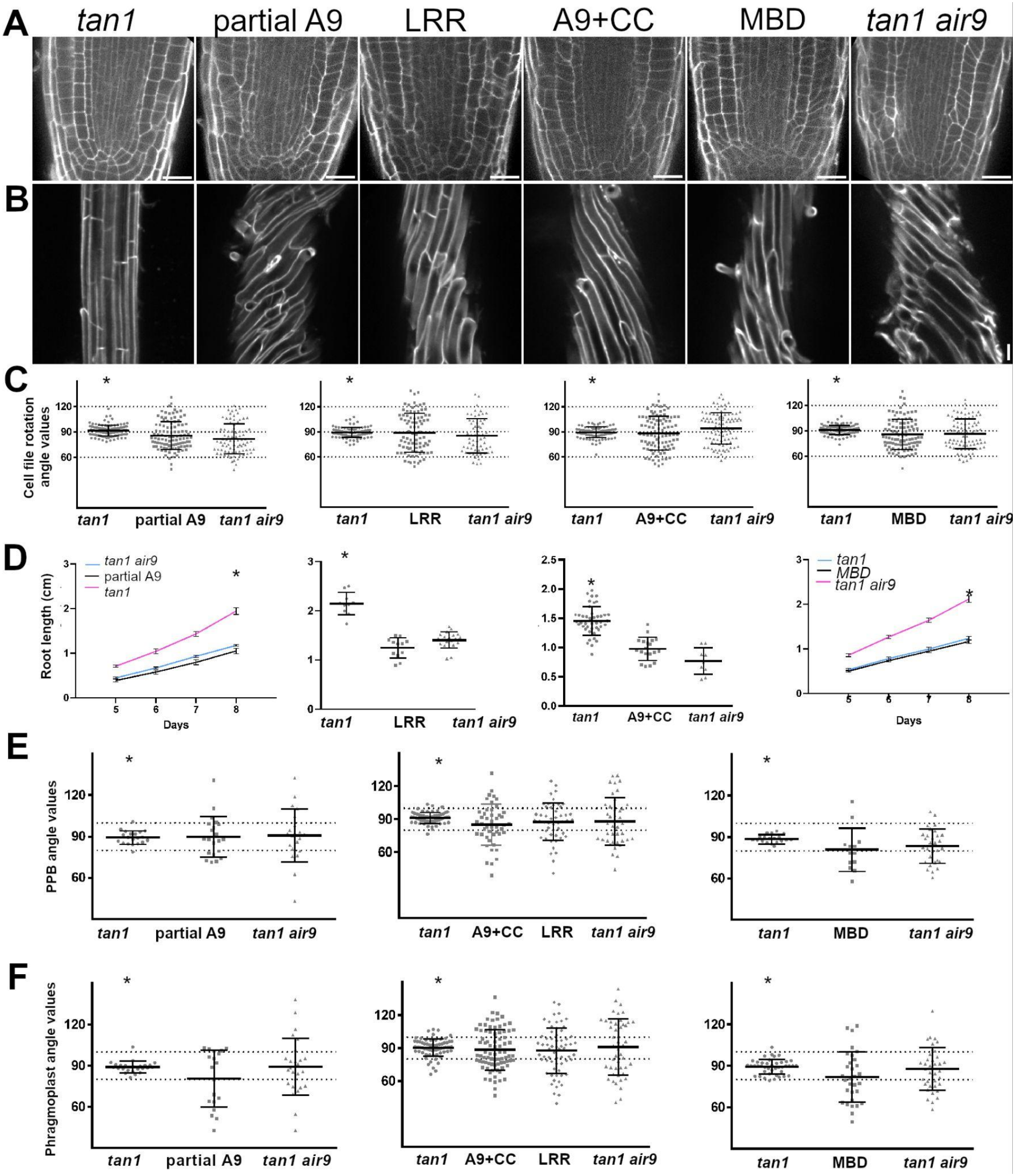
Individual domains do not rescue the *tan1 air9* double mutant phenotypes. Samples labeled “partial A9, LRR, A9+CC, and MBD” indicate *tan1 air9* lines expressing transgenes that generate those domains. A) Representative images of the root meristematic zone (top, scale bar = 20 µm) and B) differentiation zone (bottom, scale bar = 50 µm). Each represents a maximum projection of 0.2 **μ**m Z-stacks (10 sections) of propidium iodide stained differentiation zone cell walls. C) Cell file rotation angles, the asterisk indicates a significant difference in the distribution (n >20 plants for each genotype, Levene’s test, P <0.0001 D) Root length measurements from plants grown vertically on ½ MS plates, for partial A9 and MBD domain analysis, root lengths were measured from days 5-8, while the middle panels with LRR and A9+CC were measured at 8 days after stratification. The asterisks indicate that the *tan1* roots were significantly longer than others (Mann-Whitney test, P < 0.01, n >10 for each genotype) E) PPB angle values. Asterisks indicate statistically significant differences between distributions (F test, P <0.0001, n >15 for each genotype). F) Phragmoplast angle values. Asterisks indicate statistically significant differences between distributions (F test, P <0.0001, n >15 for each genotype).

**Supplementary Figure 6:**
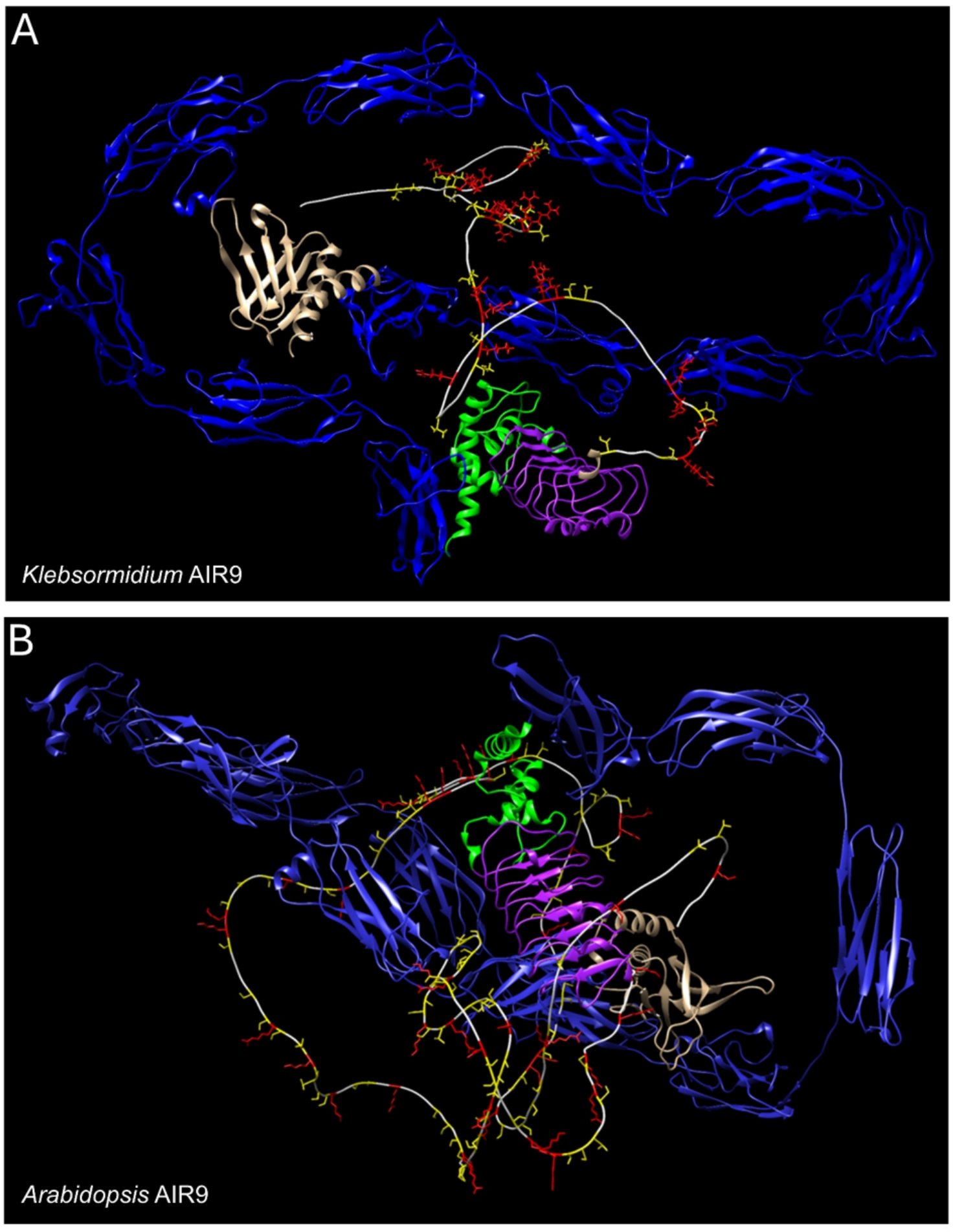
Modeled protein structures (AlphaFold2) of Klebsormidium and Arabidopsis AIR9. The protein from *Klebsormidium nitens* (in A) is very similar in overall domain organization, e.g. it has an LRR-domain followed by several IgG-like A9 domains. Importantly, while *Klebsormidium* AIR9 has an N-terminal intrinsically disordered region with a basic pI, it is significantly shorter than the *Arabidopsis* N-terminal sequence (B). Color code: N-terminal intrinsically disordered region in white with lysine and arginine residues colored in red, and serine and threonine residues colored in yellow; Leucine Rich Repeats (LRR) in purple; domain N-terminal of the A9 repeated region in green; A9 domains in blue; C-terminal coild-coil domain in cream.

**Table S1.**
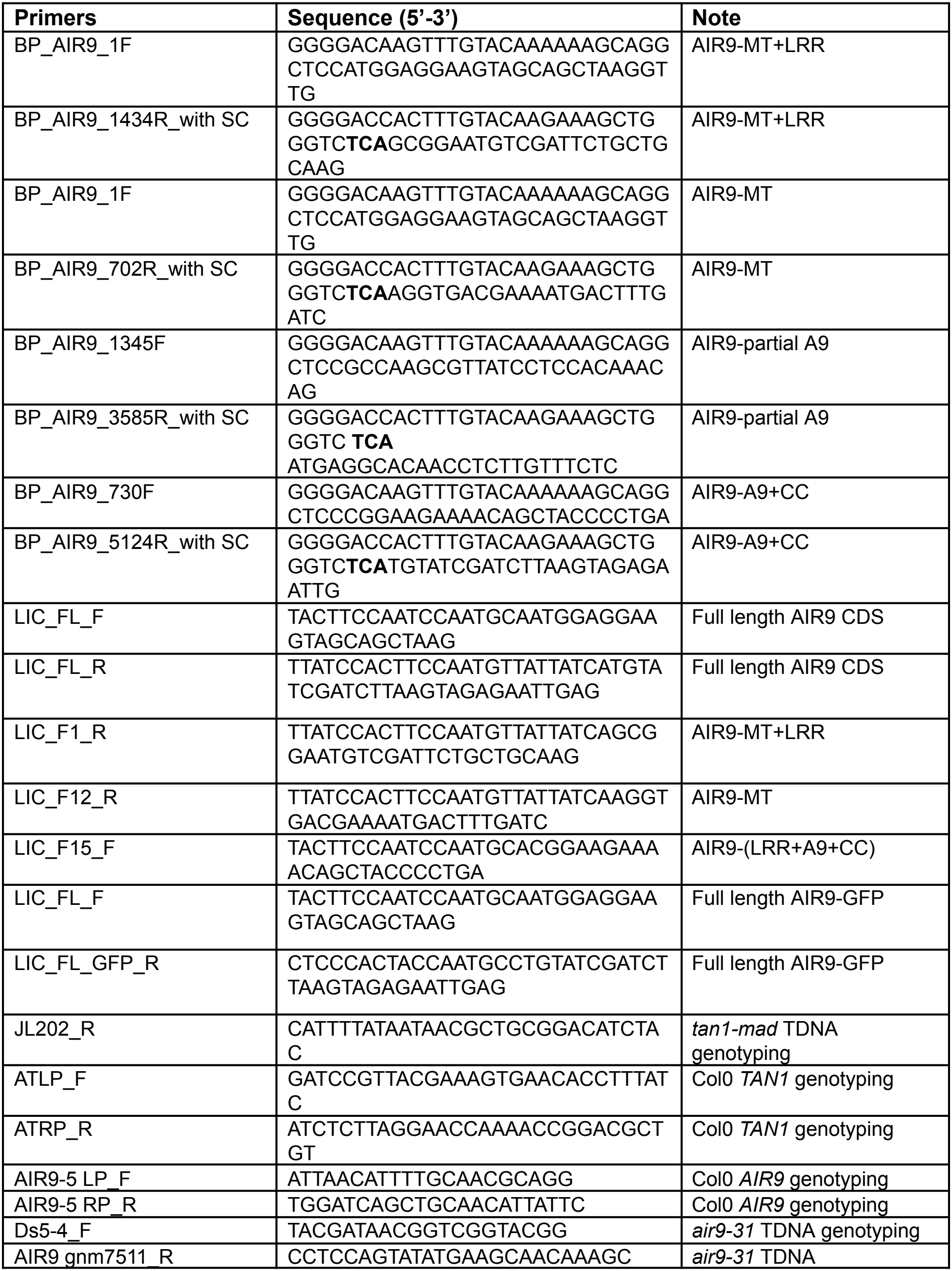
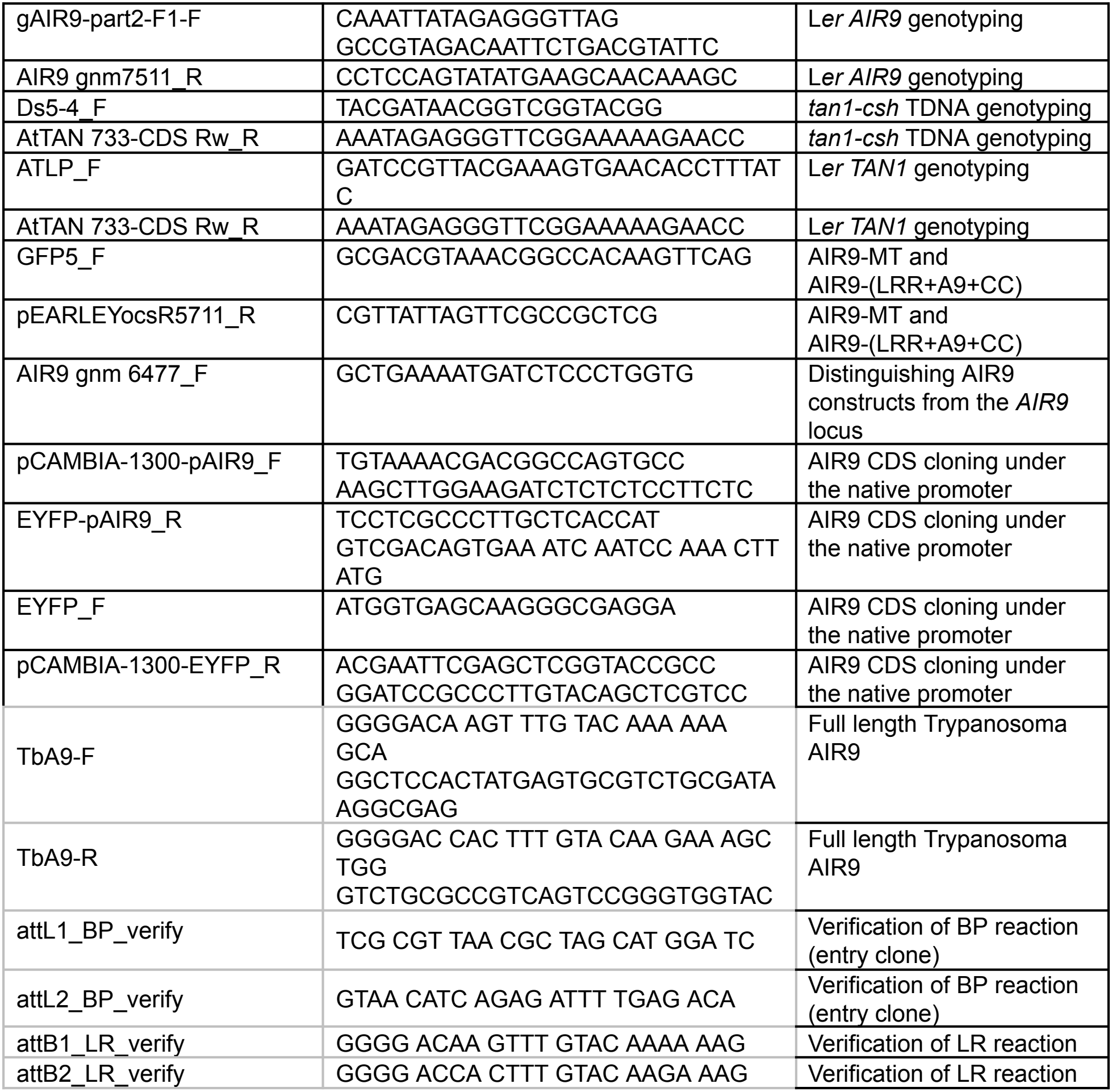
List of primers used in this study.

